# Interplay of sticker patterning and spacer energetics controls the structure and assembly kinetics of metastable condensates

**DOI:** 10.64898/2026.12.16.774600

**Authors:** David S. Kanovich, Aniruddha Chattaraj, Eugene I. Shakhnovich

## Abstract

Condensate forming biopolymers often contain a sticker-spacer architecture that yields non-trivial kinetic and thermodynamic properties. How sticker arrangement along the sequence controls condensate assembly kinetics remains underexplored. Here, we employ Langevin dynamics simulations to investigate how five representative sticker–spacer patterns differ in their propensity to form metastable condensates. Despite having identical sticker content and energetics, patterning alone produces qualitatively distinct condensates with varied degrees of internal structure. For some patterns, simulations initiated from dispersed or clustered configurations converge to distinct states, a hallmark of nonequilibrium behavior. We further show how the interplay between sticker patterning and weaker spacer interactions controls condensate morphology and highlight the role of weak spacer interactions in overcoming sequence-dependent kinetic arrest. To compare our model polymers with naturally occurring intrinsically disordered regions (IDRs), we introduce a two-dimensional patterning plane that captures sticker dispersion and patchiness. Further, using a Monte-Carlo based sequence-design algorithm capable of producing polymers with arbitrary sticker patterns, we revealed two distinct regimes in the designable space with qualitatively different degrees of kinetic arrest. Together, these results show that sticker–spacer patterning encodes emergent rules governing condensate morphology, dynamics, and stability. Our findings provide a minimal physical framework for interpreting the sequence logic of phase-separating IDRs and designing synthetic polymers with programmable mesoscale organization.

**Significance Statement:** Biomolecular condensates are often made of associative heteropolymers that are modeled as sticker-spacer polymers. Coupling of energetic separation (between stickers and spacers) and limited-valence interaction by stickers makes such polymers susceptible to kinetic arrest that yields metastable condensates. Emerging evidence suggests that metastability could be a functional strategy that evolution might exploit to achieve necessary biological tasks. In this study, we provide a set of evolutionary design principles in terms of sticker patterning and spacer energetics. We reveal sequence logics that can be harnessed to design condensates with desired emergent properties.

## Introduction

Biomolecular condensates are subcellular membraneless compartments composed of biological macromolecules (proteins and nucleic acids) that form via phase separation (1–3). By selective partitioning of specific sets of macromolecules, condensates perform diverse biological functions (4) ranging from transcription (5) and RNA processing (6) to signal transduction (7), stress responses (8), and genome organization (9). Dysregulation of condensate formation has been implicated in a growing list of pathological conditions (6, 10–13) including cancer, neurodegeneration, inflammation and autoimmune disorders.

Many condensate-forming proteins and RNAs behave as “sticker–spacer” polymers (14, 15) that is, a linear chain in which interaction-prone motifs (“stickers”) are embedded within more disordered, solubilizing regions (“spacers”). Stickers can be single amino acid residues, short linear motifs, folded domains, or RNA-binding elements that form transient reversible crosslinks. Spacers, frequently intrinsically disordered and compositionally biased, modulate these interactions by tuning the effective valence, solubility and chain flexibility. This scale-agnostic representation makes the framework suitable for multi-scale modeling and simulations.

In the context of intrinsically disordered regions (IDRs) of condensate forming proteins, identification of stickers yields the concept of molecular grammar (16–19) where the chemical makeup of amino acids varies across protein families. Nonetheless, they serve as the drivers of phase separation where mutation of stickers strongly shifts the saturation threshold (20, 21) while spacers have minimal effect in altering the phase boundary. Several machine learning-based methods (17, 22) are developed to identify stickers from protein sequence and supplement the experimental techniques.

A central challenge is to connect the one-dimensional sequence of stickers and spacers to the three-dimensional organization and mesoscale structure of condensates. Multi-component condensates often display a rich morphological texture with significant spatial heterogeneity inside (23). Also, these condensates behave as viscoelastic materials (24) which directly depends on the nature of sticker spacer sequences. Since material properties dictate the condensate function, there is a great interest in condensate design (25, 26) with designed properties.

Coarse-grained simulations and theoretical models have shown that chain valence (stickers per chain), binding affinity between stickers, and chain rigidity can control the driving force for phase separation and determine the resultant molecular networks within condensates (27–34). A more subtle factor is the role of sticker patterning along the chain. How specific sequence patterns translate into quantitative changes in condensate stability and architecture is yet to be deciphered.

Earlier attempts (35–42) to understand the effect of sticker pattern provided a set of biophysical rules underlying the condensate formation and properties. Our current work differs from the existing reports in two major ways - A. our simulation method (43) implements a hybrid approach where single-valent saturable inter-sticker bond formation protocol is combined with a traditional Langevin dynamics; this computational approach is especially suited to address scenarios where saturation of sticker valencies can play a role in dynamics and structure of emerging condensates (44, 45) B. we seek to uncover how sticker arrangement contributes to the kinetic barriers often observed in metastable condensates (44, 45).

We previously reported that sticker spacer architecture of biopolymers makes it prone to kinetic arrest where sticker valencies within a smaller cluster get saturated (44) rendering smaller clusters incapable of merging with other clusters (45). However, in these model systems, stickers were uniformly distributed along the sequence which could be different from the highly non-random arrangement of stickers often observed in natural sequences of IDPs (46). What happens if we vary the arrangement of stickers along the sequence? How does it influence kinetic arrest? Since equilibrium properties don’t depend on initial conditions, we explore the effect of kinetics by carrying out our simulations from two different initial states. Moreover, our hybrid simulation method (43) allows us to dissect the qualitatively different energetic contribution of stickers (specific) and spacers (non-specific). Each sticker has a valency of 1, meaning once a pair of stickers is bonded, they cannot take part in another bonding interaction. Spacers, on the other hand, behave as Lennard-Jones (LJ) beads that can interact with multiple partner beads at once as permitted by the excluded volume effect. This qualitative distinction in energetic contribution gives rise to a non-intuitive interplay between entropy (combinatorial and conformational) and energy. Moreover, Langevin dynamics allows us to correctly probe the dynamic properties of polymers that may not be accessible via lattice-based Monte Carlo methods.

In this work, using five representative sticker spacer polymers, we first explore the role of sequence patterns in triggering kinetic arrest. Then we probe the internal organization of condensates and the physical forces underlying such mesoscopic structures. Next, we introduce two patterning metrics (dispersion and patchy index as outlined below) to map naturally occurring IDRs (where sticker identity is well established) into a two-dimensional patterning plane. A sequence design algorithm is then used to sample biopolymers from this plane to systematically quantify sequence-dependent condensate properties and identify distinct regimes in terms of kinetic arrest propensity.

## Results

### Pattern dependent kinetic arrest

To determine how sticker - spacer patterning influences supramolecular organization, we consider a two-component heterotypic system (Fig. 1A) and perform Langevin dynamics simulations with five manually curated patterns (Fig. 1B). Each system consists of two chain types (A and B) where stickers of different types (blue and red, Fig. 1A) engage in single-valent (bonded) specific interactions (43) and all non-bonded beads participate in weak non-specific interactions, modelled after Lennard-Jones potential. Strengths of specific and non-specific interactions are tuned by two energy parameters, Es and Ens, referring to sticker and spacer interactions respectively. Both Es and Ens represent the minima of their respective interaction potentials with more negative values corresponding to stronger attractions (43).

**Figure 1:**
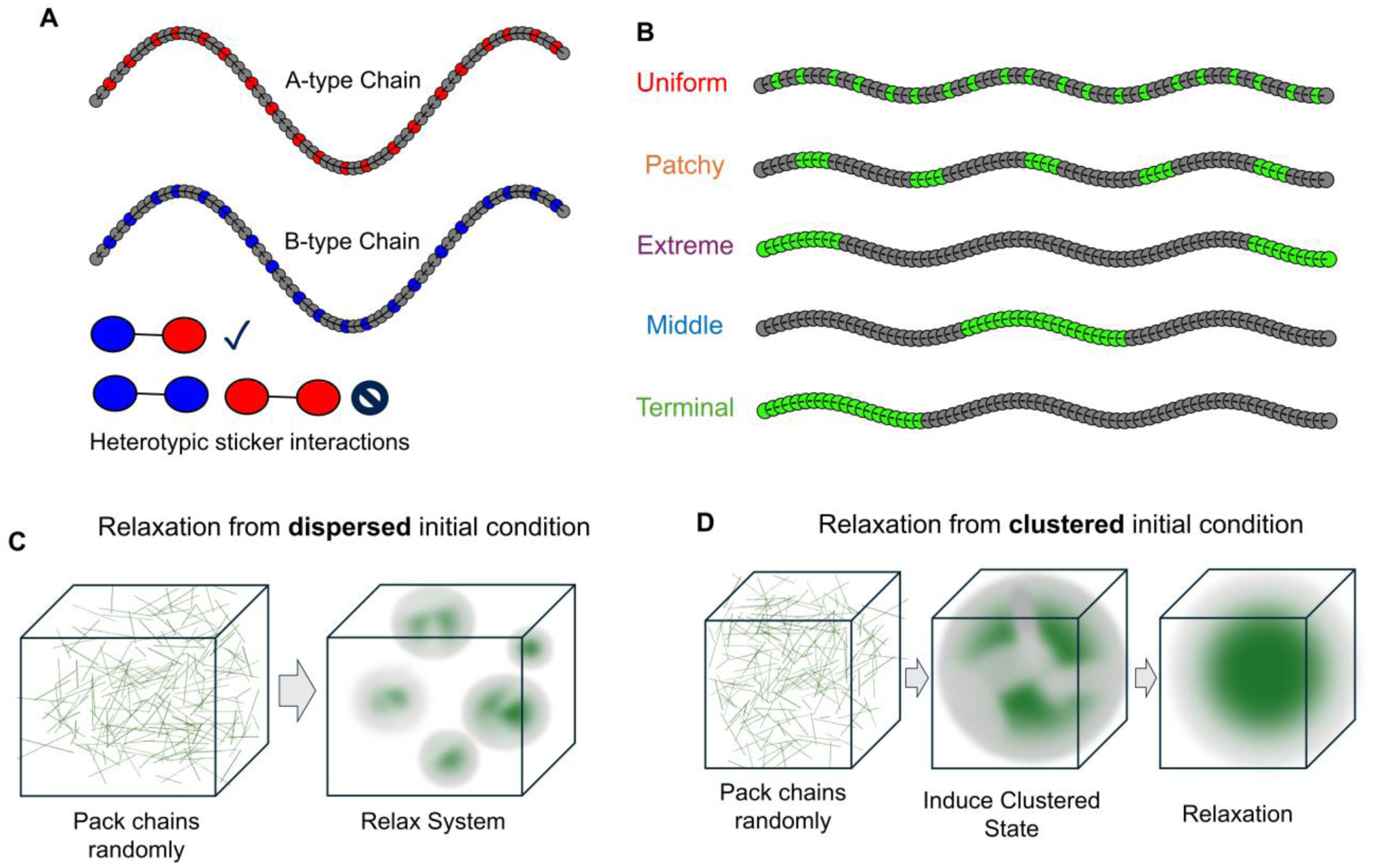
Chain architecture and simulation set up. (**A**) Our system consists of two chain types: A (red and grey beads) and B (blue and grey beads). Colored beads represent “stickers” and grey beads are “spacers”. Only heterotypic sticker (A-B) interactions are considered; bonding between stickers of the same type is not allowed. Each simulation consists of 100 A-type and 100 B-type chains (total 200 chains). (**B**) Illustration of five chain patterns. Each pattern consists of 50 spacers and 20 stickers, 70 beads total. For visual clarity, we show only one component (A-type) where green beads are stickers and grey beads are spacers. The B-type chain has identical patterns. In these patterns, stickers are differently arranged along the chain sequence. **“Uniform”**: stickers are uniformly distributed; **“Patchy”**: 5 patches, each 4 stickers long, separated by segments of 8 spacers; **“Extreme”**: 2 patches, each 10 stickers long at each end of the polymer; **“Middle”**: each end of the polymer is 25 spacers long, with all 20 stickers in the middle of the polymer; **“Terminal”**: all 20 stickers are on one end, while the 50 spacers make up the rest of the polymer. **(C)** Visual representation of simulation from dispersed initial condition. In this set up, all 200 polymers are initially packed uniformly throughout the simulation box. A standard Langevin Dynamics simulation is carried out from this initial condition. **(D)** Visual representation of simulation from clustered initial condition. In this setup, starting from 200 randomly placed polymers, we utilize metadynamics to induce a clustered state. The system is then relaxed using a standard (unbiased) Langevin Dynamics.

Each pattern consists of 50 spacers and 20 stickers (70 beads in total). Despite identical sticker content, each pattern differs in the linear arrangement of stickers along the sequence (Fig. 1B). The “uniform” pattern serves as a control, as it had been used in our previous works (44, 45). Since this pattern has single stickers well dispersed along the chain, in the next pattern, we mirror this arrangement, but with patches of stickers (“Patchy”) that are spread throughout the chain. In the next class, we wanted to place all the stickers together, as well as move this group of stickers from one end of the chain (“Terminal”) to the center (“Middle”). As an important reference, we split the stickers between both ends of the chain (“Extreme”).

To probe the susceptibility of these patterns to undergoing kinetic arrest, we employ two simulation pipelines (Figs. 1C, 1D) and compare their clustering behaviors. In one setup (Fig. 1C), we placed 200 chains (100 A-type and 100 B-type) uniformly inside a cubic volume and assessed their clustering under standard Langevin dynamics; we will refer to this strategy as “dispersed” initial condition. In an alternative setup (Fig. 1D), after initially placing 200 chains randomly, we use metadynamics simulations (45) (bias with a radius of gyration order parameter) to facilitate clustering of all the chains. Starting from these highly compacted clusters, we then relax the systems with standard Langevin dynamics; we will refer this setup as “clustered” initial condition. The clustered initial condition allows us to examine the relaxation of preassembled condensates, while the dispersed initial condition probes their spontaneous assembly from initially separated chains. We compare these protocols at the same simulation volume to identify initial-condition-dependent outcomes, and independently investigate concentration-dependent kinetic arrest by varying the volume of simulations initiated from dispersed states.

Fig. 2 shows the effect of initial conditions (IC) on condensate formation. For the unbiased Langevin dynamics simulations, the system is relaxed with Es = −6kT and Ens = −0.3kT. These energy values are the minimal pair to maintain cluster stability, as obtained from the phase diagrams (Fig. S1). Figs. 2A and 2B display post-relaxation snapshots for dispersed and clustered IC respectively. One striking observation is the spontaneous splitting (Movie S1) of a large cluster into smaller ones for the middle pattern when starting from clustered IC. On visual comparison, the sharpest difference between IC arises in the terminal pattern: when starting from a dispersed initial condition, the system converges to a multi-cluster state, similar to that of the middle pattern, rather than finding the single core-corona structure seen when starting from a clustered state. The middle pattern showed a more subtle difference, creating a greater number of smaller clusters from a dispersed IC. The uniform and patchy patterns converged to similar structures in both rounds of simulation yielding relatively homogeneous clusters. Interestingly, the extreme pattern creates a multi-phasic structure where sticker-rich regions are separated by the spacer-dense segments; but they persist as a single cluster (Movie S1) with significant spatial heterogeneity inside. Fraction of bonded stickers (Fig. S2) shows similar trends with terminal and middle displaying slightly different bond statistics for two ICs. Movie S2 helps us to better visualize the dynamicity of the clusters as well as the starting condition dependent outcome.

**Figure 2:**
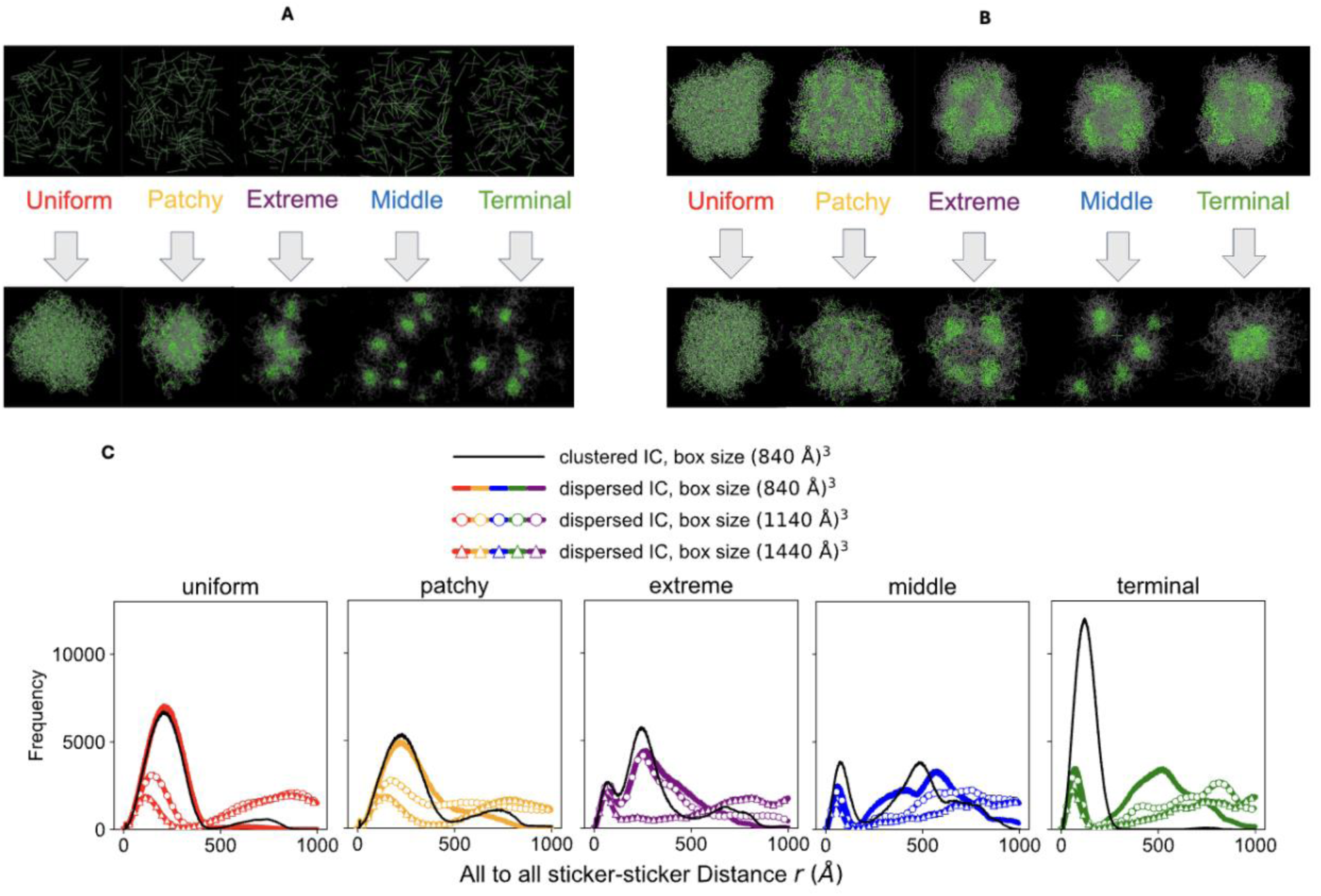
Pattern and concentration dependent kinetic arrest. **(A)** Simulation snapshots from the dispersed initial condition with box size (840 Å)^3^. **(B)** Simulation snapshots from the clustered initial condition with box size (840 Å)^3^. In **A** and **B**, Top and bottom panels show the first and last frame of the simulation time course. Sticker beads are highlighted in green and spacers are colored grey. Distinct final states depending on the initial condition indicates a kinetic arrest. **(C)** Distribution of all-to-all sticker distances in the final simulation snapshots. Black solid line: relaxation from the clustered initial condition (840 Å)^3^; colored lines: relaxation from the dispersed initial condition with box sizes of (840 Å)^3^ (solid), (1140 Å)^3^ (circles), and (1440 Å)^3^ (triangles). Each curve represents the distribution obtained from five independent stochastic simulations. The clustered initial-condition curve serves as a reference for the same-volume comparison at (840 Å)^3^; concentration dependence is assessed by comparing the three dispersed initial-condition simulations.

To investigate how concentration influences the propensity for kinetic arrest we varied the simulation volume (Fig. 2C) while starting from the dispersed initial condition. Our previous theory (44) predicts that kinetic arrest or equilibrium state are dictated by two timescales: the diffusional time *τ_diff_* for a new monomer to join a nascent cluster and *τ_ex_*_ℎ*aust*_ is the time of internal (intracluster) rearrangement that leads to exhaustion of valencies. If *τ_diff_* > *τ_ex_*_ℎ*aust*_, clusters are kinetically arrested. In the opposite case, incoming chains can join the growing clusters before their sticker valencies are saturated, allowing further cluster growth. Since *τ_diff_* increases as the concentration of free chains decreases, increasing the simulation volume while keeping the number of chains fixed should increase the propensity for kinetic arrest. At lower concentrations, the time required for a chain to encounter a nascent cluster may exceed the time required for stickers within that cluster to saturate their valencies, preventing further cluster growth. To explore this scenario, we studied cluster formation starting from dispersed IC at three box sizes: 840, 1140, and 1440 Å, using the distributions of inter-sticker distances (Fig. 2C) to characterize the resulting spatial organization.

For the smallest box size (L = 840 Å), prior to relaxation from both ICs, all patterns showed unimodal distributions, as stickers are either arranged evenly throughout the simulation box for dispersed IC or uniformly located within the artificially created condensate for clustered state (Fig. S3). After relaxation, these distributions diverged based on sticker arrangements (Fig. 2C). Starting from the clustered IC, the extreme and middle patterns showed bimodal distributions, reflecting their multiphasic structures as visualized in Fig. 2B. The peak at shorter distance indicates sticker pairs within subclusters, while longer distance peak captures sticker pairs between subclusters. These bimodal distributions are also observed when starting from dispersed state (L = 840 Å). Similarly, for uniform and patchy, both ICs yield qualitatively similar results indicating an initial-condition-independent or equilibrium-like behavior for the smallest box size. For the terminal pattern, on the other hand, comparison of distributions, from two ICs at same volume (L = 840 Å), indicates that it produces qualitatively different profiles between dispersed (solid green) and clustered (black) IC, indicating a kinetic arrest at dispersed IC. These trends, thus far, indicate that uniform, patchy, extreme and middle patterns converge to similar spatial organizations at box size 840 Å irrespective of initial conditions, a hallmark of equilibrium-like behavior while terminal pattern exhibits kinetic arrest at this box size.

However, once we repeat the dispersed IC simulations with larger volumes (L = 1140, 1440 Å), we observe progressively different spatial organizations across all five patterns (Fig. 2C). At the largest volume (L = 1440 Å), all patterns remain distributed among multiple clusters rather than forming a single large condensate over the simulated timescale, consistent with kinetic arrest. This behavior is particularly striking for the uniform and patchy patterns, which form large clusters when starting from dispersed IC at L = 840 Å. As concentration decreases, τ_diff_ increases relative to τ_exhaust_, allowing stickers within nascent clusters to saturate before additional chains arrive. Once these valencies are exhausted, further cluster growth becomes kinetically hindered, even for patterns that readily assemble at higher concentrations.

Our volume titration simulations highlight an important point. All our patterns are prone to kinetic arrest at sufficiently low concentrations, consistent with our theoretical predictions (44, 45). This behavior arises from the competition between the diffusional time required for new chains to encounter growing clusters and the internal rearrangement time required to exhaust sticker valencies. However, sticker patterning controls the relative susceptibility to kinetic arrest, determining how readily clusters become arrested as the concentration of chains decreases. Thus, the propensity for kinetic arrest depends not only on sticker-spacer architecture, but also on the conditions under which condensates assemble.

### Pattern-dependent internal organization of condensates

To map the sequence pattern with kinetic arrest tendency, we wanted to probe how sequence patterning influences the conformation of individual chains within the condensate. The pattern-dependent internal structures of condensate might reveal the molecular logic of why some chains are more prone to kinetics arrest over others. To this end, for both starting conditions, we analyzed the distribution of end-to-end distances for all 200 chains across the five architectures (Figs. 3A, 3B). For this analysis, we used the smallest box (L = 840 Å) simulation for the dispersed condition, as the origin of kinetic arrest is largely sequence dependent at this volume.

**Figure 3:**
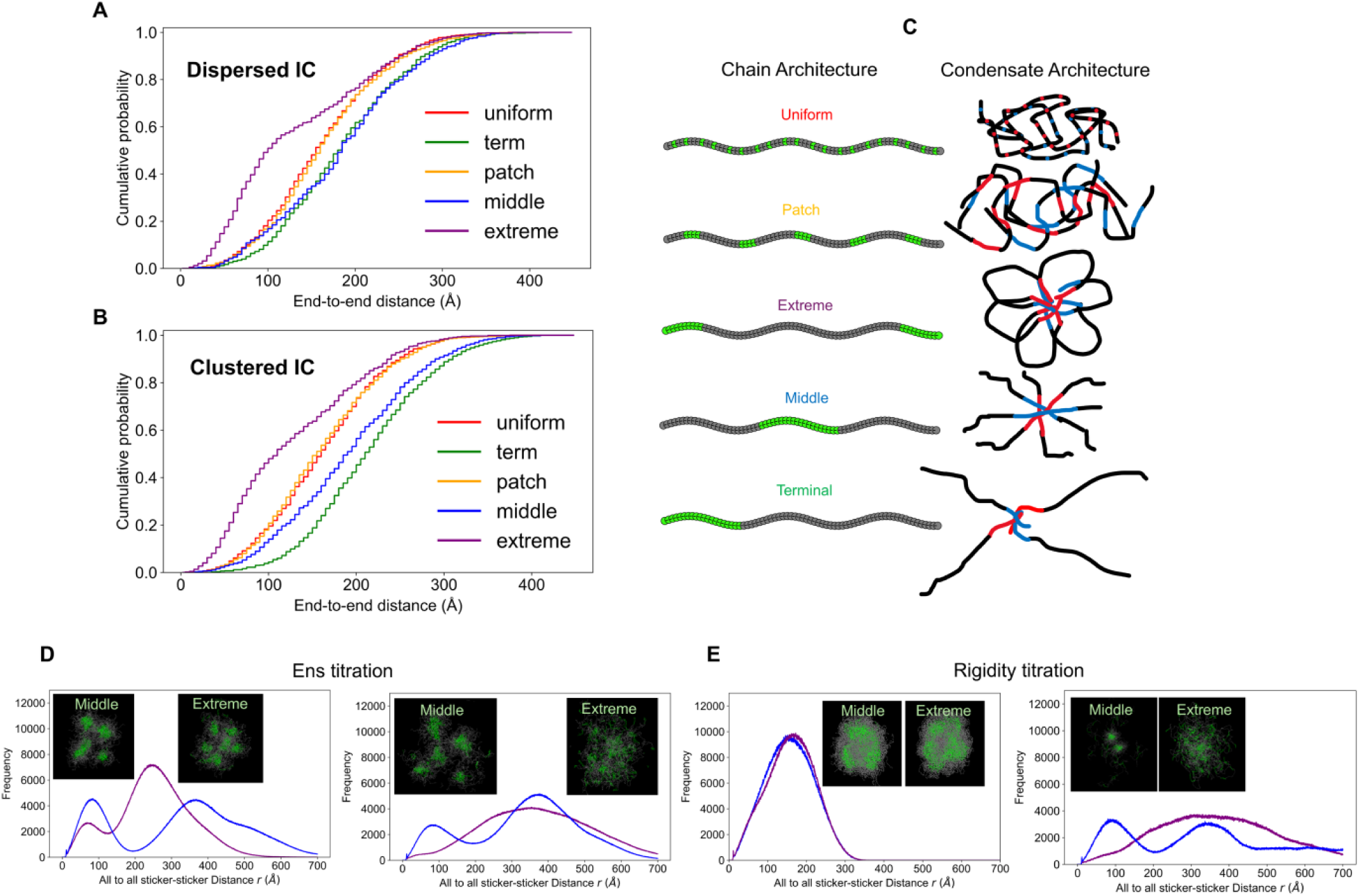
Competition between spacer energy and entropy controls the internal organization of condensates. **(A, B)** Cumulative Distribution of the end-to-end distances of individual chains from dispersed and clustered initial condition respectively. Each pattern is color coded. **(C)** Illustration of inferred organizations of individual chains within the condensate. The left column shows the chain patterns, and right column shows the corresponding chain conformations. Blue and red stickers highlight different chain types. **(D)** Effect on non-specific (Ens) energy in maintaining condensate internal structure. Relaxation from a clustered state (Fig. 2B) yields bimodal sticker-to-sticker distance, for middle and extreme patterns, at Ens = −0.3kT. Starting from this configuration, the system is relaxed with Ens = −0.2kT. Left and right panels show the first and last snapshot of this lowered Ens simulation. **(E)** Effect of chain rigidity on condensate structure. For middle and extreme patterns, starting from clustered state (Fig. 2B), chains are made twice more rigid. Left and right panels show the first and last snapshot of this enhanced rigidity simulation. For each condition, we run 5 stochastic trials to get robust statistics. In D & E, blue is middle, and purple is extreme.

The end-to-end distance distributions differ between patterns (Figs. 3A, 3B). The extreme pattern displayed the lowest end-to-end distances, indicating highest compaction inside condensates. By contrast, uniform and patchy patterns showed remarkably similar distributions, consistent with broadly distributed stickers in these conformations. The terminal and middle patterns exhibited the most extended chains. These distributions overlap when starting from the dispersed IC, but from the clustered IC, where chains with terminal pattern form a singular core-corona structure, its chains are slightly more extended than in the smaller clusters formed by the middle pattern.

To extract more statistical information, we also analyzed the radius of gyration (Fig. S4) and intrachain distance maps (Fig. S5) of individual chains across patterns. Based on these estimates, we infer the chain organizations (Fig. 3C) inside the condensate. In the terminal architecture, all stickers localize at one end, driving that end into the core while the long spacer block extends outward. In the middle architecture, stickers anchor the chain center into the core while both spacer arms project outward. For the extreme pattern, the chains bend sharply to position both sticker-rich termini inside micelle-like cores. The homogeneous distribution of stickers, for uniform and patchy, is reflected in the intermediate level of chain compaction (Figs. 3A, 3B).

To further validate our proposed physical models, we perform two sets of computational experiments on middle and extreme patterns. Starting from the equilibrated configuration (Es = - 6kT, Ens = −0.3kT) of clustered IC (lower snapshots in Fig. 2B), we again relaxed the system with same sticker energy (Es = −6kT) but slightly weaker non-specific energy (Ens = −0.2kT). Upon weakening non-specific attraction (Fig. 3D), extreme loses its multiphasic structure, whereas middle maintains a robust multiphasic state, as reported by the unimodal vs. bimodal inter-sticker distance profiles. Extreme chains require a threshold amount of nonspecific cohesion to offset the entropic cost of bending both sticker-rich termini into micelle-like cores. Middle chains anchor their sticker block centrally and are less sensitive to reductions in Ens. These chain conformations are corroborated by the intrachain distance maps in Fig. S5. Our chain bending hypothesis was further confirmed in simulations with increased chain rigidity (Fig. 3E). By increasing the energetic penalty of chain bending by 2x, we effectively increased the stiffness of chains. Starting from the clustered IC (upper frame of Fig. 2B), we see that multiphasic structure is retained in middle systems, while extreme systems have no internal organization. These results support the physical picture that chain bending is necessary for multiphasic organization in the extreme pattern. This comparative analysis also sheds light on why chains with the terminal pattern are more prone to kinetic arrest. Since its stickers are buried in the cluster core, starting from the dispersed state quickly leads to smaller clusters where stickers with saturated valencies are stuck in their cores (Fig. 2A). Later, we will show a more systematic connection between the intra-condensate chain organization and kinetic arrest tendency, for a wider set of sequence patterns.

### Effect of non-specific interactions in overcoming kinetic barrier

Having found that the coupling of sticker patterning and spacer energetics can finetune the self-assembled structures within the condensates, we sought to probe the effects of nonspecific attraction on the clustering dynamics. To that end, starting from the dispersed IC (L = 840 Å), we compared cluster size distributions under full Lennard-Jones (LJ) interactions (attraction + repulsion) and repulsive-only Weeks–Chandler–Andersen (WCA) interactions (Fig. 4A). By removing both intra- and interchain nonspecific attractions while retaining short-range repulsion, we isolate the role of nonspecific cohesion. Specific sticker–sticker interactions remain unchanged. We compare these interaction schemes at two sticker interaction strengths, −4 kT and −6 kT (Fig. 4B).

**Figure 4:**
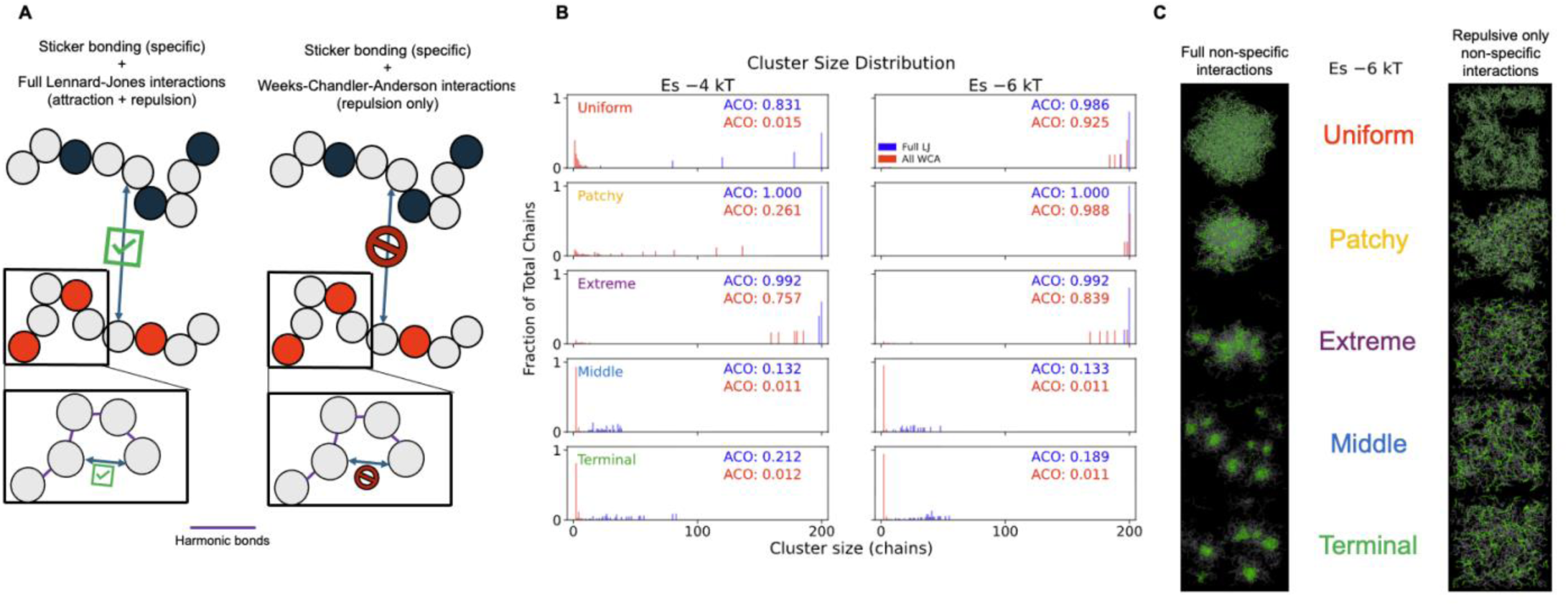
Role of non-specific attractions in overcoming sequence-dependent kinetic barrier. **(A)** Illustration of two modes of non-specific interactions. In left, both specific and non-specific interactions are active. Non-specific interactions are modelled by LJ potential which has both short-range repulsion and long-range attraction. In right, apart from sticker-sticker (specific) crosslinking, any pairwise interaction is modelled after WCA potential which has only repulsive component. In other words, the non-specific attractions are globally turned off in WCA case. **(B)** Comparison of cluster Size distributions (averaged over 5 runs) in the presence of full LJ (blue) and WCA (red) potentials. Distributions are compared for five patterns across two specific energies, Es = −4kT and −6kT. Simulations are started from dispersed initial conditions in a cubic simulation box of side length 840 Å. **(C)** Simulation snapshots (final time frame) for five patterns under two conditions at Es = −6kT. Stickers appear in green and spacers in grey.

To compute clustering tendency, we compare a statistical parameter (see Methods) called average clustering occupancy or ACO, as introduced previously (43, 47). In this method, we first compute the cluster size distribution where fraction of chains in each cluster is reported against the cluster size. ACO captures the statistical average of such a distribution which is again normalized by the total chain counts to get a metric that is comparable across different simulation conditions. For instance, *ACO* ∼ 1 if all the chains are part of one large cluster, and 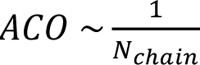 if all the chains exist as unbound monomers. So for any cluster size distribution, ACO reports a normalized quantity that can vary between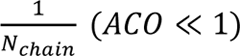 (*ACO* ≪ 1) and 1. By comparing ACOs in the presence or absence of nonspecific attraction, we can quantify differences in cluster size distributions that reflect the tendency toward kinetic arrest.

At Es = −6 kT, the uniform and patchy patterns (Fig. 4B) maintained high ACOs in both conditions (0.986 vs. 0.925 and 1.000 vs. 0.998, respectively). However, at Es = −4 kT, removing nonspecific attraction substantially reduced clustering in both patterns, with ACO decreasing from 0.831 to 0.015 for uniform and from 1.000 to 0.261 for patchy. Removing nonspecific attraction also resulted in less compaction (Fig. 4C). The extreme pattern had somewhat smaller clusters under WCA conditions, with ACO values of 0.757 and 0.839 at Es = −4 and −6 kT, respectively, compared with 0.992 under full LJ interactions. Although these high ACOs suggest strong clustering, snapshots (Fig. 4C) and sticker-sticker distance distributions (Fig. S6) show an extended network lacking the spatial organization observed under full LJ interactions. Clustering in both middle and terminal patterns stalled after chains dimerized or formed small oligomers when nonspecific attraction was removed, as the long patches of stickers on these chains quickly saturate each other’s valencies and rely on nonspecific cohesion to further recruit oligomerization partners. This trend is consistent across multiple Es values (Fig. S7). Movie S3 displays the dramatic differences between uniform and terminal patterns in the absence of nonspecific attraction.

We noticed that our patterns seemed to follow a spectrum in their dependence on spacer energetics. The uniform and patchy patterns, with stickers well dispersed throughout their chains, exhibit sticker-driven clustering at stronger sticker interaction energies but depend more strongly on nonspecific attraction at weaker sticker energies. When we isolate these stickers to either side of the chain, in the extreme pattern, we observe that sticker interactions drive clustering, but the system fails to reproduce the compact, multiphasic organization seen in the presence of nonspecific attraction. When these stickers are brought into a singular patch on the chain, in the middle or on the terminus of the chain (Figs. 1A, 4B), clustering itself is strongly dependent on weak nonspecific interactions across the sticker energies investigated. Having observed this trend, we sought to define metrics that characterize both the extent of sticker dispersion along the chain and the degree of sticker adjacency.

### Mapping IDRs into a patterning plane

To measure the extent to which stickers are dispersed along the chain, we introduce a parameter called dispersion index (H), by calculating a spatial entropy that captures both local and global sticker distribution (Fig. 5A). First, to measure local dispersion, we slide a periodic window of a given length (bL or boxLength) along the chain and count the number of stickers in each window. These counts are then normalized by the total number of stickers present in the sequence to obtain probabilities (*p_i_*). So *p_i_* is the number of stickers in the i^th^ window divided by the total number of stickers. An entropy of this probability distribution is defined as,

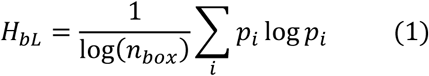

**Figure 5:**
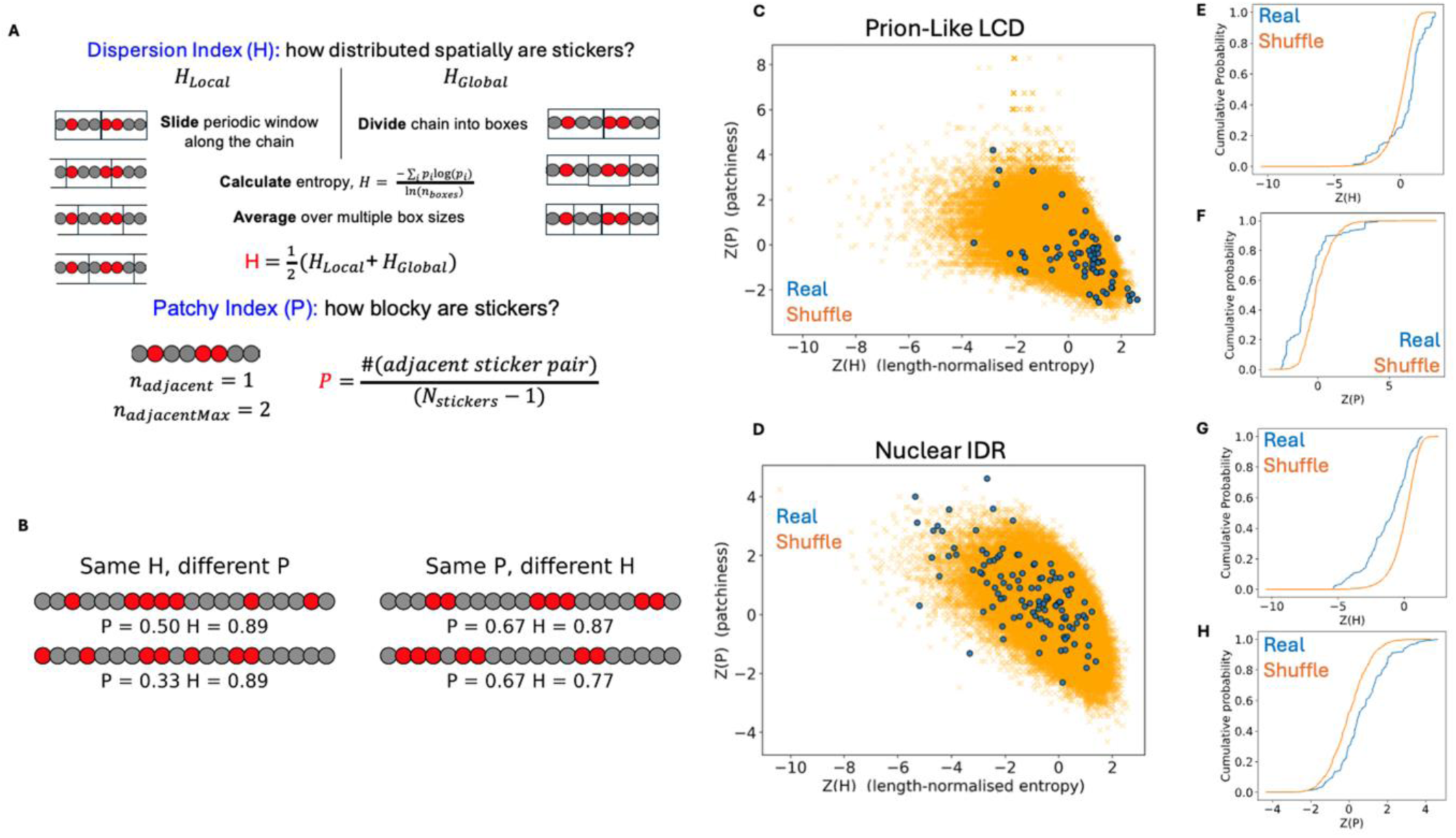
Quantification of sticker patterning in two classes of natural IDRs. **(A)** Protocols to calculate two patterning related parameters, dispersion index (H) and patchiness index (P), of a sticker-spacer polymer. H captures how stickers are dispersed along the sequence, while P reports on the tendency of stickers being part of a multi-sticker patch. **(B)** Examples of H and P metrics. In the left column, for both chains, stickers are well distributed throughout the chain (same H), but the top chain has more stickers that have a neighbor (higher P). In the right column, for both chains, there are two doublets and one triplet (hence same P), but spatial dispersion of these patches is different (hence different H). **(C,E,F)** Sticker patterning in Prion-like low complexity domains (PLCDs), where Phenylalanine, Tyrosine, and Arginine are assigned as stickers. **(D,G,H)** Sticker patterning in IDRs that belong to nuclear proteins, where Glutamic Acid and Lysine are assigned as stickers. **C** and **D** show a comparison of the Z-scores for dispersion and patchiness (normalized for sequence length) for real sequences (blue) compared to randomly scrambled sequences (orange). **E** and **G** show comparisons of the cumulative distributions of Z(H) between real and shuffled sequences, while **F** and **H** shows the same comparison for Z(P). For PLCDs, *N_real_* = 145, *N_s_*_ℎ*uffle*_ = 145000. For Nuclear IDRs, *N_real_* = 113, *N_s_*_ℎ*uffle*_ = 113000.

A periodic boundary approach is taken to account for incomplete segments (last box) near the sequence end. We repeat the process for two box lengths (bL = 4 and 5). This local entropy, *H_local_*, reports on how evenly stickers are distributed across local sequence neighborhoods. Second, to measure global dispersion, we divide the full chain into larger boxes (halves, thirds, and fourths) and calculate the entropy of sticker counts across these boxes using the same Equation 1. This global entropy, *H_global_* captures where sticker-rich regions are positioned along the full sequence. The final dispersion index is then defined as,

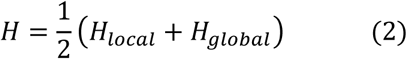

Our H parameter is similar, in spirit, with the patterning parameter (kappa) introduced in the NARDINI framework (48). When stickers are dispersed throughout, the sequence has a high H, while a lower H suggests spatially dense stickers. To quantify the clustering of stickers in the chain, we introduce a patchy index (P). It is calculated by counting the number of neighboring sticker pairs in the chain (Fig. 5A), divided by the total possible number of sticker pairs, *N_sticker_* − 1. This enables us to place a chain sequence in a 2-dimensional patterning plane, where H captures dispersion and P captures blockiness. These two metrics capture distinct features of sticker patterning (Fig. 5B, S8). Two sequences can have similar dispersion but different patchiness if their stickers are distributed over similar sequence length scales but differ in the number of adjacent sticker pairs. Conversely, two sequences can have similar patchiness but different dispersion if they contain the identical degree of sticker patches, but these patches are positioned differently along the chain. Thus, H and P together distinguish sequence patterns that would not be separable using either metric alone.

To connect our idealized sequences with real systems, we wanted to calculate patterning metrics for phase-separating protein sequences with known sticker identities. This analysis also serves to provide upper and lower bounds of H and P in naturally occurring sequences. Since lengths of protein sequences vary in a broad range and our H parameter varies with sequence length, we computed Z-scores for both H and P to obtain a length-independent comparison. To do so, we first constructed a reference dataset for sequences with a given sticker count (k) and length (L).

To that end, for a given composition (k, L pair), we designed 10^4^ randomly shuffled sequences to extract a mean (*μ*) and standard deviation (*σ*), for both H and P. Then for a protein with sticker content k and length L, we determined Z-scores of their H and P parameters to characterize their sequence patterns

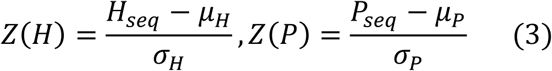

We compared prion-like low-complexity domains (PLCDs, Fig. 5C) and intrinsically disordered regions (IDRs) of nuclear proteins (Fig. 5D), assigning tyrosine, phenylalanine, and arginine as stickers in PLCDs (21, 36), and glutamate and lysine as putative electrostatic interaction sites in nuclear IDRs (46, 48). These assignments reflect the distinct molecular interactions associated with the two sequence families: aromatic and cation–π interactions in PLCDs, and electrostatic interactions involving oppositely charged residues in nuclear IDRs. For our binary patterning analysis, we classified these residues as stickers and all remaining residues as spacers. In Z(P) vs. Z(H) plane, we notice an anticorrelation (also observed for random sequences, Fig. S8), as sequences that are very dispersed are limited in their ability to place adjacent stickers, and vice versa. Z-scores near zero indicate sticker arrangements typical of composition-preserving randomized sequences, while larger absolute Z-scores indicate greater deviations from random patterning. We use |Z| ≥ 2 as an approximate threshold for identifying sequences with substantial deviations from the randomized ensemble.

In comparing PLCDs and nuclear IDRs to randomly scrambled controls (Fig. S9), we observe opposing trends: PLCDs tend to be more dispersed (Fig. 5E) and less patchy (Fig. 5F), while nuclear IDRs favor lower dispersion (Fig. 5G) and higher patchiness (Fig. 5H). Direct statistical comparisons between the two families confirm significantly greater dispersion in PLCDs (p = 7.22 × 10⁻²⁵) and significantly greater patchiness in nuclear IDRs (p = 1.16 × 10⁻¹⁸), as determined by one-sided Brunner–Munzel tests (Fig. S9). Stickers in PLCDs tend to be arranged similarly to our “uniform” pattern, while nuclear IDRs display behavior more closely resembling our “patchy” pattern. Swapping sticker identities (using E and K in PLCDs and F, Y, and R in nuclear IDRs) removes the distinction (data not shown) between real sequences and randomly shuffled controls.

We next sought to develop a method to systematically sample sequences from this patterning plane and simulate their phase behavior using Langevin dynamics.

### Designing sticker spacer polymers with arbitrary patterns

We devised a Monte-Carlo sequence design algorithm (Fig. 6A) that allows us to generate chains for given combinations of Z(H) and Z(P) values. This “simulated annealing” in sequence space type algorithm, first introduced here (49, 50), starts with a randomly generated chain of length and sticker content provided by the user, and swaps beads, calculating Z(H) and Z(P) at each step in order to minimize the cost,

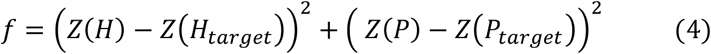

which is defined as the distance of the current patchiness and dispersion values from the targets set by the user (see Methods). This enables us to explore the feasibility space in Z(H) vs. Z(P) plane. Since H and P share a mutual constraint, not all combinations of Z(H) and Z(P) are possible to achieve.

We considered a 70-bead long chain with 20 stickers, a configuration shared by our prototypical patterns in Fig. 1B. To explore the feasibility space, we scanned target values Z(H) and Z(P) across the Z(H) vs. Z(P) plane and compared each target coordinate to the sequence ultimately found by the sequence design algorithm (Fig. 6B). Cyan points represent the initial target pair of Z-values, while magenta points represent the solutions obtained by the algorithm, and arrows connect each target to its corresponding solution. If H and P were fully independent, each target would be reached exactly. Instead, many targets are mapped to nearby achievable solutions, demonstrating that finite chain length, fixed sticker content, and the coupling between dispersion and patchiness constrain the accessible sequence space. Indeed, for a set of random sequences (Fig. S8) we observe a mutual constraint between Z(H) and Z(P). Intuitively, sequences that are highly dispersed are limited in their ability to place adjacent stickers, while highly patchy sequences cannot remain strongly dispersed. However, we should note that there is a broad distribution along both dimensions (Fig. 6B) suggesting the possibility of creating sequences of different spatial dispersions (H) that share same patchiness (P) and vice versa.

**Figure 6:**
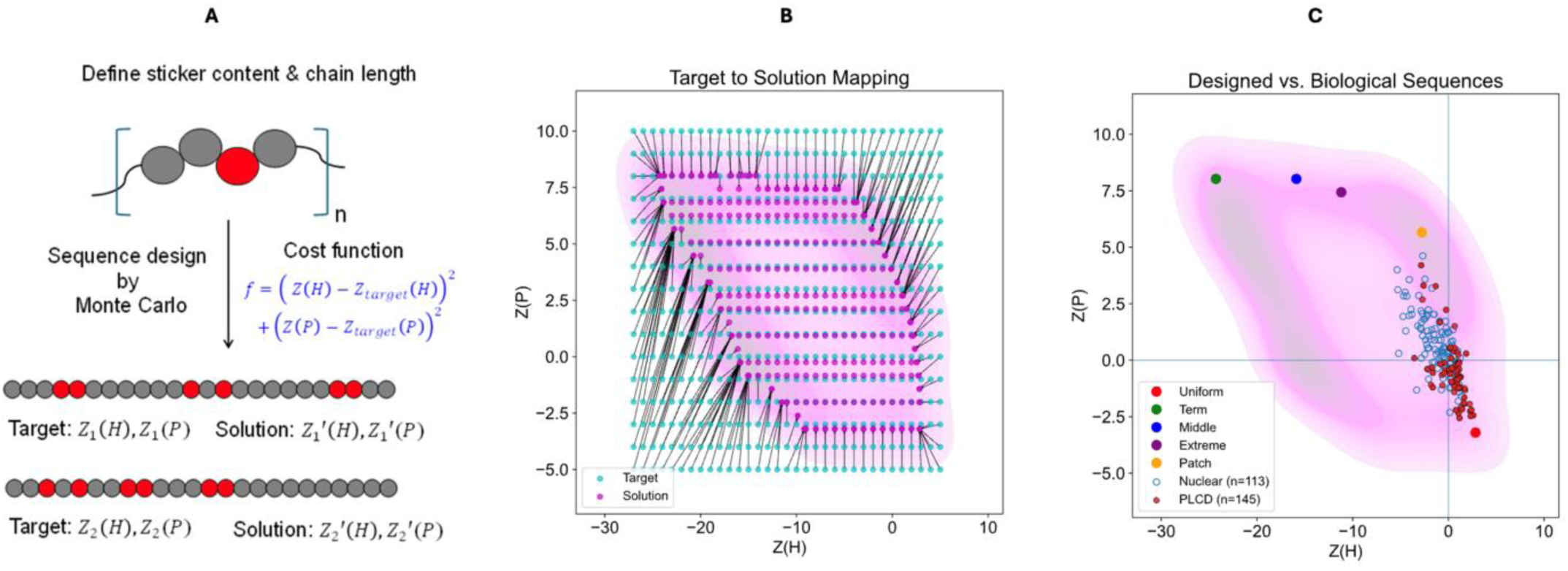
Monte Carlo based sticker-spacer sequence design. **(A)** Schematic illustration of the Monte-Carlo Sequence Design Algorithm. Given sticker fraction and chain length, the pipeline designs a chain with a target Z(H) and Z(P). Since H and P are not completely independent, some combinations might not be feasible; the designed sequence may have *Z*(*H*^′^) and *Z*(*P*^′^) that are different from *Z*(*H_target_*) and *Z*(*P_target_*). **(B)** Target-to-solution mapping in the Z(P) versus Z(H) plane. Cyan points indicate requested target coordinates, magenta points indicate the achieved coordinates of designed sequences, and arrows connect each target to its corresponding solution. Deviations between target and solution reflect constraints imposed by finite chain length, fixed sticker content, and coupling between dispersion and patchiness. **(C)** Designed sequence space compared with biological and prototypical (considered in Fig. 1) sequences. The pink density shows the region of Z(H), Z(P) space accessed by the design algorithm. Filled colored points indicate the five prototypical 70-bead, 20-sticker patterns. Open points show biological IDRs projected into the same normalized patterning plane, with nuclear IDRs (blue) and PLCDs (red) shown separately. The comparison places manually chosen model sequences, designed sequences, and naturally occurring IDRs in a common patterning coordinate system.

The sequence design algorithm yielded a bounded feasibility space for 70-bead chains with 20 stickers (Fig. 6C) which shares the same general anticorrelation trend found with real sequences (Figs. 5C,D). We then projected our five prototypical sequences into this plane as highlighted by colored circles (Fig. 6C). The middle, terminal, and extreme patterns occupy the low-dispersion, high-patchiness side of the feasibility space, while the uniform pattern lies on the opposite end. The patchy pattern lies along the upper boundary of the shaded region, with intermediate values for both dispersion and patchiness.

To compare our idealized sequences with biological IDRs, we mapped these IDR sequences onto the feasibility plane (empty circles, Fig. 6C). Despite having variations in length and sticker content, the Z(H) and Z(P) values allow the sequences to be projected into the same normalized coordinate system. This comparison places manually selected model patterns (filled colored circle), designed 70-mer sequences (magenta shade), and naturally occurring IDRs (empty colored circles) in a common patterning plane (Fig. 6C). Thus, the sequence-design algorithm provides a bridge between the small number of hand-selected patterns used in the first half of this study and a broader, systematically sampled sequence space. We next asked whether movement across this patterning space produces systematic changes in condensate properties.

### Designed sequences reveal a map between patterning space and condensate properties

To determine whether the Z(H), Z(P) plane is not only descriptive of sequence architecture, but also predictive of condensate behavior, we simulated designed sequences sampled across the feasibility space. All these sequences have the same length and sticker content, allowing differences in condensate behavior to be attributed to sticker arrangement rather than sticker abundance. We performed these simulations in a cubic box of side length 840 Å, allowing us to systematically examine how sticker patterning influences condensate connectivity, density, and individual-chain organization.

We first visualized representative chain architectures across the feasibility space (Fig. 7A). Moving through this plane changes both the local clustering of stickers (Patchiness) and their global placement (dispersion) along the chain. In the low-dispersion, high-patchiness region, stickers are concentrated into large blocks that occupy restricted positions along the chain. In the high-dispersion, low-patchiness region, stickers are more uniformly distributed across the sequence. Representative simulation snapshots show that these sequence-level differences map onto distinct condensate morphologies, ranging from sparse or multi-cluster states to dense, compact clusters.

**Figure 7:**
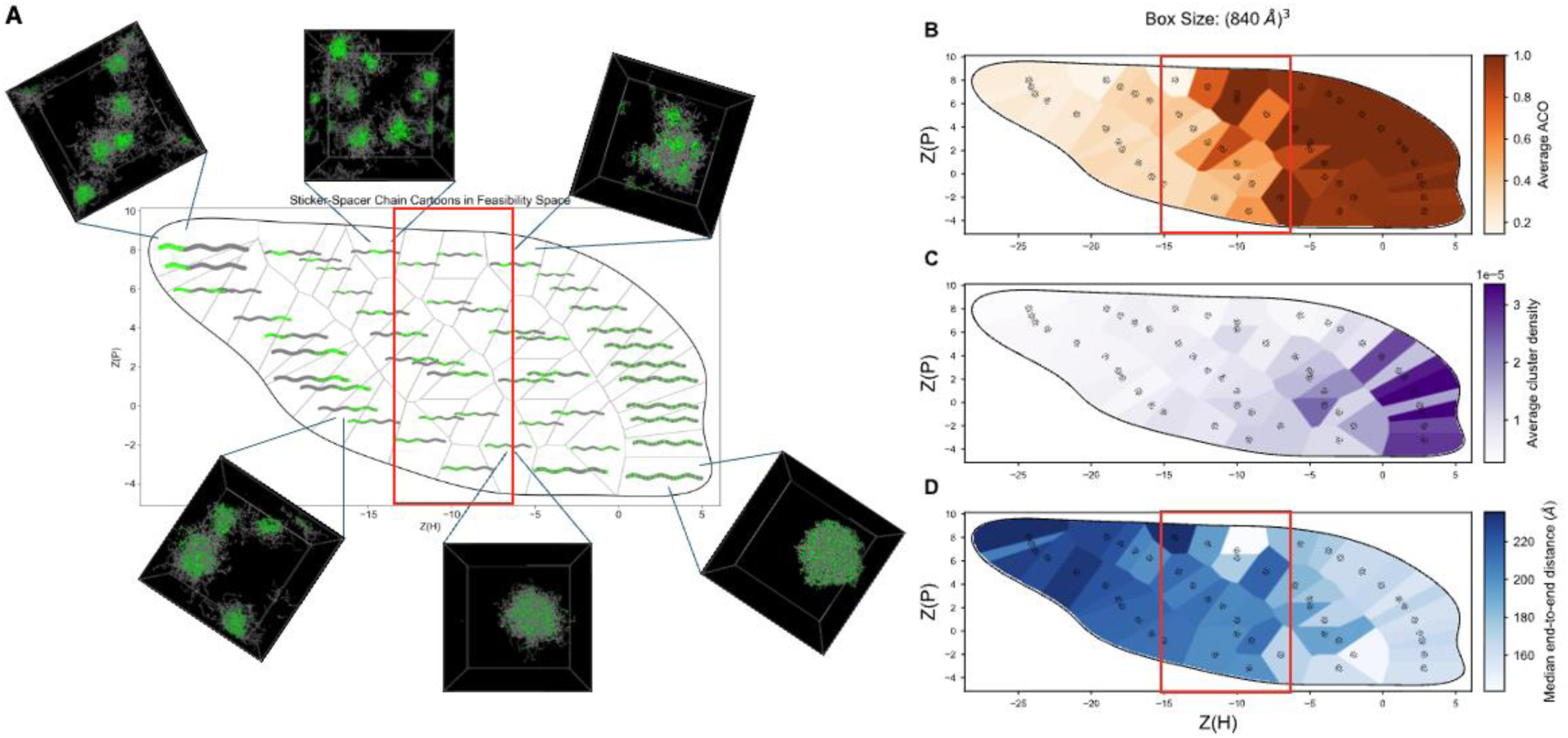
Designed sequences across the feasible patterning space produce distinct condensate properties. **(A)** Illustration of sticker-spacer architectures across the Z(H), Z(P) feasibility space, with representative simulation snapshots illustrating how different regions of sequence space map onto distinct condensate morphologies. Green segments indicate stickers and grey segments indicate spacers. **(B)** Heatmap of average cluster occupancy, ACO, across the feasible space. Higher ACO indicates greater incorporation of chains into large clusters. **(C)** Heatmap of average cluster density across the same sequence space. Density reports the compactness of assembled clusters. **(D)** Heatmap of median chain end-to-end distance. This metric reports how chain organization within clusters varies across sequence patterning space. Heatmaps in panels B–D were constructed using Voronoi tessellation of the 50 simulated sequences, with the outer boundary defined by kernel density estimation of all 528 sequences generated by the Monte Carlo design algorithm. Red boxes in panels A, B, and D highlight a region of intermediate sticker dispersion in which variations in patchiness at comparable dispersion are associated with substantial changes in average cluster occupancy and median chain end-to-end distance.

Quantification of clustering behavior reveals distinct regimes in the patterning plane (Figs. 7B–D), where sequences occupying the upper-left region produce qualitatively different condensates from those in the lower-right region. We computed three metrics: (7B) average cluster occupancy or ACO, which characterizes the size of connected clusters; (7C) cluster density, which measures their spatial compactness; and (7D) median chain end-to-end distance, which reports how individual-chain conformations vary across the patterning space.

The ACO trend (Fig. 7B) reflects the propensity of the system to produce one large cluster versus multiple smaller clusters. Sequences that resemble our uniform or patchy patterns (Fig. 1B) tend to produce one large cluster, while terminal-like sequences tend to form multiple smaller clusters. This observation generalizes the trend found with the five representative sequences (Fig. 2). Across much of the feasibility space, sticker dispersion appears to be the dominant determinant of clustering behavior, with sequences exhibiting lower dispersion and higher patchiness generally forming smaller clusters. However, the red-boxed region in Fig. 7B, corresponding to intermediate dispersion (approximately Z(H) = −15 to −7), reveals a substantial dependence on patchiness. There lies a transition in clustering behavior around the diagonal line of this red box region where condensate properties change considerably. Moving vertically through this region, and thus varying Z(P) while maintaining comparable Z(H), produces marked changes in ACO, with higher patchiness favoring larger connected clusters in parts of the highlighted region. This observation is consistent with the relatively strong clustering tendency (Fig. 4B) of the extreme pattern despite its localized sticker arrangement. Thus, while dispersion largely determines the overall clustering tendency, our systematic exploration reveals a “sensitive zone” in terms of both patchiness and dispersion of individual sequences that can significantly modify clustering behavior.

Since ACO reports chain connectivity within the system, we computed cluster density to gauge the spatial structure of condensates. The trend in cluster density (Fig. 7C) reveals that sequences producing larger clusters also tend to form denser condensates, although the correspondence is not exact. Moving along the upper-right boundary of the sequence space produces clusters that are less dense. For instance, patchy-like sequences can produce less-compact clusters than uniform-like sequences. This may reflect the heterogeneous localization of stickers within clusters, as suggested by the representative snapshots in Fig. 7A. Accommodating interactions between spatially separated sticker patches can require clusters to swell, resulting in lower density. This trend indicates that sequence patterning controls both assembly and packing, two related but separable properties.

Finally, we measured the median chain end-to-end distance across the patterning space (Fig. 7D) to characterize the conformations adopted by individual polymers. Sequences with low dispersion and high patchiness generally exhibit larger end-to-end distances, consistent with the extended spacer-rich segments observed in the terminal and middle architectures (Figure 3). In contrast, more dispersed sequences tend to adopt comparatively compact conformations. However, as with ACO, the red-boxed intermediate-dispersion region (Fig. 7D) exhibits a pronounced dependence on patchiness. Sequences with comparable Z(H) can display substantially different end-to-end distances as Z(P) varies, with some highly patchy sequences adopting more compact conformations. This behavior is consistent with the extreme architecture, whose sticker-rich termini bend inward to produce compact chain conformations (Fig. 3C). Together, these results demonstrate that dispersion and patchiness provide complementary information about sequence architecture. The combined effect of both these variables creates a boundary (red box) where condensate properties show qualitative difference. The lower right section of the sequence plane tends to dense large clusters where the upper left segment displays a collection of clusters that are relatively less dense. Therefore, this boundary may also serve as the transition line where kinetic arrest propensity of the system alters significantly.

## Discussion

Condensates made of sticker spacer biopolymers demonstrate complex kinetic and thermodynamic behaviors that starkly deviate from the physical intuition derived from simple homopolymers. The difference in energetic contribution of stickers and spacers (45), coupled with single-valent nature of sticker interactions, reshapes the idea of coalescence driven by surface tension as well as internal structure of biomolecular condensates. When stickers within a condensate get saturated, condensates exhibit a slow merging tendency (kinetic arrest) yielding a steady size distribution (44). Such size distributed droplets can be functionally useful (51) where the statistical shape of the distribution itself can be exploited to achieve disparate modes of biological (signaling response, for example) task.

Another important aspect is spatial heterogeneity often observed within biological condensates. Several recent studies suggested that such heterogeneity may have functional importance. For instance, Ramat et al. (52) showed a bi-phasic structure of germ granule (a RNA-protein condensate) where mRNA translation takes place at the outer phase of the condensate. Our previous work (51), in the context of Arp2/3 mediated actin signaling, demonstrated that the enrichment of Arp2/3 at the condensate surface is important to catalyze actin polymerization. Ferric & Misteli (53) proposed that functional complexity of transcriptional condensates may dictate their internal spatial structures. These reports collectively point to a structure – function relationship where intra-condensate spatial organization may have a functional context. It immediately raises a relevant question: what structural parameters of biopolymers can evolution leverage to build such multiphasic condensates? Our current study proposes one set of biophysical rules in terms of sticker patterning coupled with interaction energetics. We also systematically examine the effect of patterning on triggering kinetic arrest and extend our understanding beyond equally spaced stickers (uniform in Fig. 1B) in creating metastable droplets. The kinetic arrest scenario depends on two characteristic time scales: *τ_diff_* is the time needed of a diffusional encounter of a growing cluster by a new chain and *τ_ex_*_ℎ*aust*_ is the time needed to saturate all available valencies within an existing nascent cluster. When *τ_diff_* > *τ_ex_*_ℎ*aust*_, clusters have enough time to saturate their valencies before new monomer arrives and kinetic arrest ensues. In the opposite case clusters of various sizes, including monomers, coalesce to form an equilibrated single droplet (44). Our simulations further support this picture and provide additional insights into sticker pattern dependency on kinetic arrest. As expected, larger box size (lower effective concentration, longer *τ_diff_*) brings about higher propensity for kinetic arrest. The sticker patterning and non-specific spacer energetics affect the rearrangement time, *τ_ex_*_ℎ*aust*_. For example, the blocky patterns that feature stickers that are highly clustered along the sequence are more prone to kinetic arrest because it takes less reptation time of intracluster chain diffusion to saturate valencies in a contiguous pattern of stickers in the sequence. Our findings indeed show a similar dependence of kinetic arrest on sticker pattern.

Using five prototypical sequence patterns (Fig. 1B), we first demonstrated the role of initial conditions in determining condensate assembly (Fig. 2). Depending on the initial state, the “terminal” pattern can either form a single large droplet or a collection of smaller, kinetically arrested droplets. This dependence on assembly history may have biological implications. For example, condensation at the site of mRNA or protein production could yield a different outcome than condensation following diffusion away from the production site. Experimental findings by Lin et al. (54) support the broader importance of assembly history in determining condensate organization. Studying Whi3–RNA condensates, they found that simultaneous addition of different RNA species produced well-mixed condensates, whereas delayed addition to preformed condensates resulted in compositionally distinct assemblies. They further demonstrated that synchronizing RNA production in vivo increased colocalization of the different RNA species. These findings highlight how dynamical arrest can preserve distinct condensate states depending on the order and timing of assembly. While their experiments focused on condensate composition rather than size distributions, both studies demonstrate that kinetic constraints can produce distinct condensate organizations from the same molecular components.

We then mapped the sequence patterning to mesoscopic organization of the condensates (Fig. 3). Our study unveils the subtle interplay of energy and entropy in determining the condensate structure that stems from the differential energetic contribution of stickers and spacers and their arrangement in a sequence. An important observation is the loss of multiphasic organization upon a small change in non-specific energy, Ens (Fig. 3D). Since formulation of non-specific interactions in our model can be directly mapped to the solubility of the spacer segment, environmental condition (pH, ionic strength etc.) may serve as a tunable knob to alter spacer energetics, which in turn can reversibly finetune the internal structure of the condensate. This non-specific energy also plays a crucial role in overcoming kinetic arrest (Fig. 4). Krishnan et al. (55) showed an optimal spacer energetics regime where polymer (similar to our “middle” pattern) phase separation is promoted by elevated dwell time. Our analysis shows that uniform and patchy patterns can sustain large molecular networks without nonspecific attraction at stronger sticker interaction energies, but depend more strongly on nonspecific cohesion when sticker interactions are weaker. By contrast, terminal and middle patterns remain largely restricted to small clusters in the absence of nonspecific attraction across the sticker energies investigated. On the level of individual proteins, Lukatsky et al. (56) theoretically showed how amino acid patterns along the protein sequence can be mapped to their promiscuity. Our current work extends the idea that non-specific interactions provide a context-dependent functional solution at the mesoscale.

To get an intuition about real sequences, we first computed sticker patterning in two canonical families of IDRs (Fig. 5). This analysis revealed that different IDR classes occupy distinct regions of the Z(H), Z(P) plane, supporting the notion (46) that sticker patterning is not random with respect to protein families. We then developed a Monte Carlo sequence-design framework, inspired by our previous method (49, 50), to map the feasible patterning space for fixed-length polymers with fixed sticker content (Fig. 6). By simulating designed sequences across this space, we found that sticker patterning systematically influences average cluster occupancy, condensate density, and individual-chain conformations (Fig. 7). Thus, the H/P framework provides not only a descriptive classification of sticker-spacer sequences, but also a route for predicting and designing mesoscale condensate properties.

Overall, this study contributes to our growing understanding of molecular grammar underlying the phase behavior of biological condensates. Not only the sequence composition, but also the spatial arrangements of stickers serve as a tunable parameter that evolution can control to achieve desired assembly kinetics and condensate architecture.

## Materials and Methods

### Sticker-spacer model and Langevin dynamics simulations

We have used the CASPULE framework (43) to setup and perform Langevin dynamics simulations. Apart from the extensive <u>documentation</u> available at the CASPULE website, full simulation input files and implementation details are provided in a publicly available GitHub repository: https://github.com/dkanovich/StickerPatterning

For convenience, we summarize the key features here:

We modeled condensate-forming polymers as coarse-grained sticker-spacer chains. Each chain contained 70 beads, of which 20 were stickers and the remaining beads were spacers. Simulations contained 100 A-type chains and 100 B-type chains. A-type and B-type chains had identical sticker-spacer patterns but differed in sticker identity, such that only heterotypic A-B sticker bonds were allowed. All other beads contributed to excluded-volume and non-specific interactions.

Consecutive beads along each chain were connected by harmonic bonds. Non-bonded interactions were represented by Lennard-Jones (LJ) potentials, termed non-specific interactions with interaction energy Ens. Ens represents the minimum of the LJ potential, with more negative values corresponding to stronger attractions. Specific sticker-sticker interactions were implemented as saturable heterotypic bonds, modeled by a shifted harmonic potential with a cutoff and interaction energy Es. Similarly, Es represents the potential energy minimum, with its absolute magnitude determining the strength of specific interactions. Each sticker was allowed to form at most one specific bond at a time, so that stickers behaved as single-valent interaction sites. Homotypic A-A and B-B sticker bonding was not considered. Spacers could engage with multiple beads simultaneously, subject to excluded-volume constraints.

To investigate the contribution of nonspecific attraction to clustering, we performed control simulations in which all nonbonded bead pairs interacted through a repulsive-only Weeks–Chandler–Andersen (WCA) potential instead of the full Lennard-Jones (LJ) potential. Both conditions used ε = 0.18 kcal/mol and σ = 10 Å. The full LJ potential had a cutoff of 25 Å, whereas the WCA potential was truncated at its minimum, 2^1/6^σ = 11.224620 Å, and shifted to zero at the cutoff. This eliminates both intra- and interchain nonspecific attraction while preserving the original short-range repulsive forces. Specific sticker–sticker bonding interactions, including their energy, valency, and formation and breakage rules, remained unchanged.

To distinguish kinetic effects from final-state organization, we used two initialization protocols. In the dispersed initial condition, chains were placed randomly throughout the simulation box and relaxed directly using Langevin dynamics. In the clustered initial condition, chains were first compacted using meta dynamics with a radius of gyration order parameter, then the bias was removed and the system was relaxed using unbiased Langevin dynamics. Unless otherwise stated, each condition was simulated for 5 independent stochastic replicates.

Five manually curated patterns were used to probe the effect of sticker arrangement at fixed length and sticker content: uniform, patchy, extreme, middle, and terminal. Each pattern contained 20 stickers and 50 spacers. These sequences were chosen to span different combinations of sticker dispersion and sticker adjacency.

Langevin dynamics simulations are performed in a 3D cubic box with periodic boundary conditions.

### Cluster property calculations

Clusters were identified using bond-based graph constructions. Two chains were assigned to the same cluster if there was at least one sticker-sticker bond between the chains. Cluster-level quantities were computed for each timeframe and then averaged over 5 independent trajectories.

Normalized average cluster occupancy (ACO_norm_) is defined as,

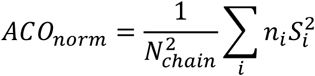

where *n_i_* is the number of clusters of size *S_i_* and *N_c_*_ℎ*ain*_ is the total chain count. Higher ACO corresponds to greater incorporation of chains into large clusters. Cluster density was calculated as 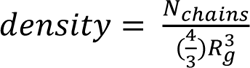. Intra-cluster A-B sticker organization was quantified by computing distances between A and B stickers belonging to chains in the same cluster. The counts of pairs at each distance were normalized by the total number of possible A-B pairs in that cluster, to avoid cluster-size dependence and isolate sticker organization. End-to-end distances were calculated as the Euclidean distance between the first and last bead of each chain. Sticker–sticker distance distributions were computed over all 7,960,000 unique intermolecular sticker pairs, corresponding to all pairwise combinations among 4,000 stickers (20 stickers on each of 200 chains) after excluding pairs belonging to the same chain (190 pairs on each chain). Distributions were pooled over 5 independent replicates unless otherwise stated.

### Biological IDR datasets

We analyzed two classes of biological IDRs: prion-like low-complexity domains and nuclear IDRs. For PLCDs, phenylalanine, tyrosine, and arginine were assigned as stickers, with all other residues treated as spacers. For nuclear IDRs, glutamic acid and lysine were assigned as stickers.

145 PLCDs, source (57): from https://github.com/Pappulab/Data-and-Analysis-for-PLCD-Mixtures/tree/main/PLCD_Sequences

113 nuclear IDRs, source (46): https://github.com/kierstenruff/RUFF_KING_Grammars_of_IDRs_using_NARDINI-/tree/main/general_data

To create a control dataset, as visualized in Fig. 5, we generated 1,000 random shuffles per biological sequence, yielding 145,000 PLCD and 113,000 nuclear IDR shuffled controls.

### Monte Carlo sequence design and visualization of the feasibility space

We used simulated-annealing-type algorithm to design binary sticker–spacer sequences of length L = 70 containing k = 20 stickers and 50 spacers. For each target pair (*Z*(*H_target_*), *Z*(*P_target_*)), we initialized a random sequence with k = 20 and L = 70. The objective function we wanted minimize reads,

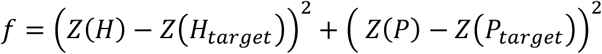

Here *Z*(*H*), *Z*(*P*)) characterizes a sequence at the current instance. We randomly swapped two positions from the current sequence and compute the functional difference between the proposed and current sequence, Δ*f* = *f_proposed_* − *f_current_*.

If Δ*f* ≤ 0, the proposed sequence was accepted with probability 1.

If Δ*f* > 0, we sampled a uniform (*u*) number between 0 and 1 and accepted the swap if 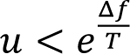. Rejected swaps were reverted.

At the start of each epoch, we set the annealing temperature to T = 10.0 and multiplied it by 0.999 after each attempted swap. Each restart comprised 12 epochs of 20,000 attempted swaps. The lowest-cost sequence encountered in each epoch initialized the next epoch. For each target pair, we retained the sequence with the lowest objective value across eight independently seeded restarts.

To connect sequence coordinates to condensate properties, we selected 50 designed sequences spanning the feasible Z(H), Z(P) space. All designed sequences had *L* = 70 and *N_sticker_* = 20. Each sequence was simulated at box size (840 Å)^3^ and contained 200 chains. For each sequence and box size, we ran 5 independent replicates and computed ACO, cluster density, and A-B sticker organization as described above.

To visualize how condensate properties vary across the sequence patterning space (Figs. 7B–D), we constructed a Voronoi tessellation using the Z(H) and Z(P) coordinates of the 50 simulated sequences. Each sequence served as a seed point, with its Voronoi cell defined as the region closer to that sequence than to any other in the Z(H), Z(P) plane. To define the outer boundary of the spatial maps, we performed two-dimensional Gaussian kernel density estimation (KDE) using all 528 sequences generated by the Monte Carlo sequence-design algorithm. The KDE was calculated using Scott’s rule for bandwidth selection, and the outer boundary was defined by the contour at 20% of the maximum estimated density, selecting the contour enclosing the largest area. The Voronoi cells were restricted to this boundary and colored according to the corresponding simulated sequence’s average cluster occupancy, cluster density, or median chain end-to-end distance.

## Author contributions

D.S.K, A.C, E.I.S designed research, performed research, analyzed the data and wrote the paper.

## Code availability

Simulation input files, analysis scripts, sequence-design code, and figure-generation scripts are available at a public GitHub repository: https://github.com/dkanovich/StickerPatterning.

## Acknowledgments

We thank Sayantan Mondal and Vaibhav Mohanty for useful discussions. We are thankful to Harvard FAS-RC High Performing Computing facility. We greatly acknowledge funding support from NIH (Grant 5R35GM139571).

## Movie Legends

**Movie S1:** Sticker pattern controls condensate cohesion and internal organization Simulation trajectories showing relaxation of the **middle** and **extreme** sticker patterns from an initially clustered state. Sticker beads are shown in green and spacer beads in grey. Despite identical chain length, sticker content, and interaction parameters, the two sticker arrangements produce distinct assembly dynamics. The middle pattern reorganizes by separating into smaller sticker-rich assemblies, whereas the extreme pattern retains a cohesive condensate while developing spatially separated sticker-rich domains, illustrating the emergence of pattern-dependent multiphasic organization.

**Movie S2:** Effect of initial condition depends on sticker pattern Simulation trajectories comparing relaxation from **clustered** and **dispersed** initial conditions for the terminal, middle, and extreme sticker patterns. The upper row shows simulations initialized from a compact cluster generated by metadynamics, whereas the lower row shows simulations initialized with chains dispersed throughout the simulation box. Sticker beads are shown in green and spacer beads in grey. The terminal pattern exhibits the strongest dependence on initial condition, forming a large cohesive condensate from the clustered state but remaining kinetically arrested in multiple smaller assemblies from the dispersed state. The middle pattern also shows initial-condition-dependent assembly, whereas the extreme pattern more closely converges toward a similar organized state from the two initial conditions. These trajectories illustrate how sticker arrangement modulates susceptibility to kinetic arrest.

**Movie S3:** Effect of spacer energetics depends on pattern Simulation trajectories comparing the **terminal** and **uniform** sticker patterns with full Lennard-Jones (LJ) nonspecific interactions or repulsive-only Weeks–Chandler–Andersen (WCA) interactions between all beads, while sticker–sticker interaction rules remain unchanged. Simulations are initiated from the dispersed condition at Eₛ = −6 kBT. Sticker beads are shown in green and spacer beads in grey. In the terminal pattern, removal of nonspecific attraction strongly suppresses higher-order assembly, reducing the average cluster occupancy (ACO) from approximately 0.189 with full LJ interactions to 0.011 under WCA. In contrast, the uniform pattern remains extensively clustered under both conditions, with ACO values of approximately 0.986 and 0.925, respectively. The trajectories demonstrate that weak nonspecific attractions are essential for overcoming kinetic arrest in some sticker architectures but have comparatively little effect on others at this sticker interaction strength.

