## Supplementary Figures for "Interplay of sticker patterning and spacer energetics controls the structure and assembly kinetics of metastable condensates"

Correspondence: shakhnovich@chemistry.harvard.edu

### Supplementary figures

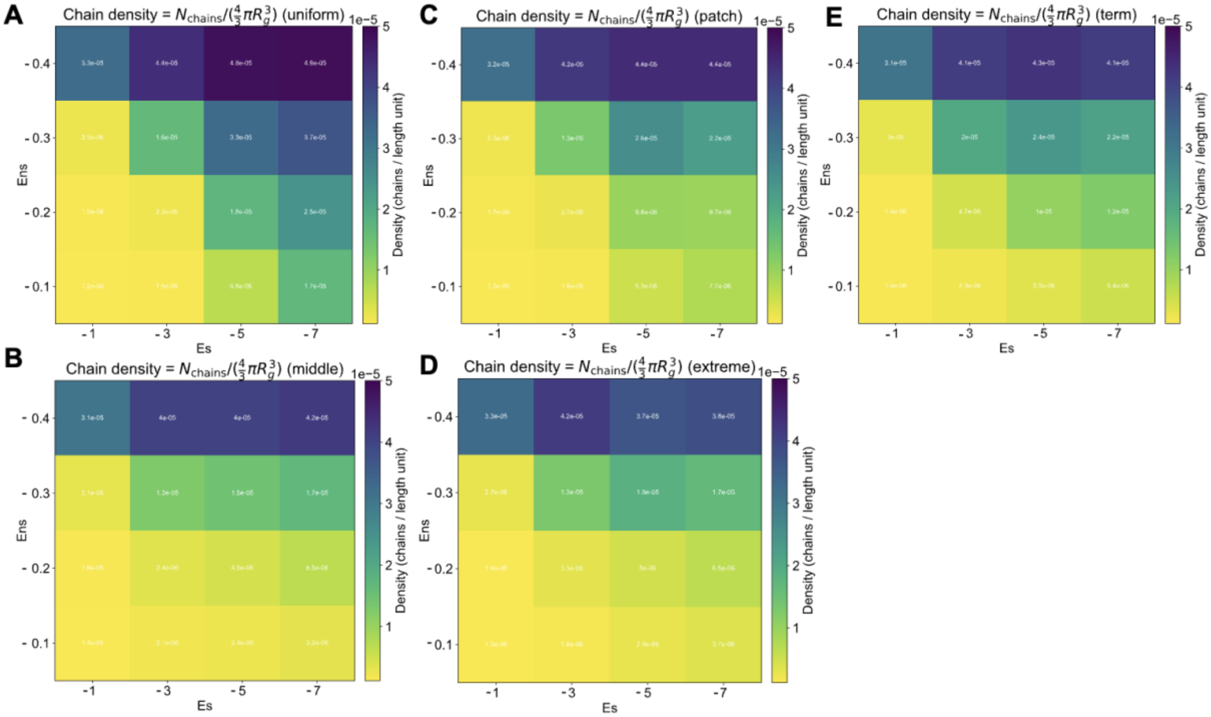


**Figure S1: Intracluster density phase diagrams of selected patterns** Final chain density as a function of sticker interaction strength, $E_s$, and non-specific interaction strength, $E_{ns}$, for the five hand-picked sticker–spacer patterns: **(A)** uniform, **(B)** middle, **(C)** patchy, **(D)** extreme, and **(E)** terminal. Chain density was calculated as $N_{\text{chains}}/(4\pi R_g^3/3)$, where $N_{\text{chains}}$ is the number of chains and $R_g$ is the radius of gyration of the assembled system. Color and values within each cell indicate the resulting chain density. The phase diagrams show that condensate density depends on both sticker and spacer energetics and on the linear arrangement of stickers along the chain.

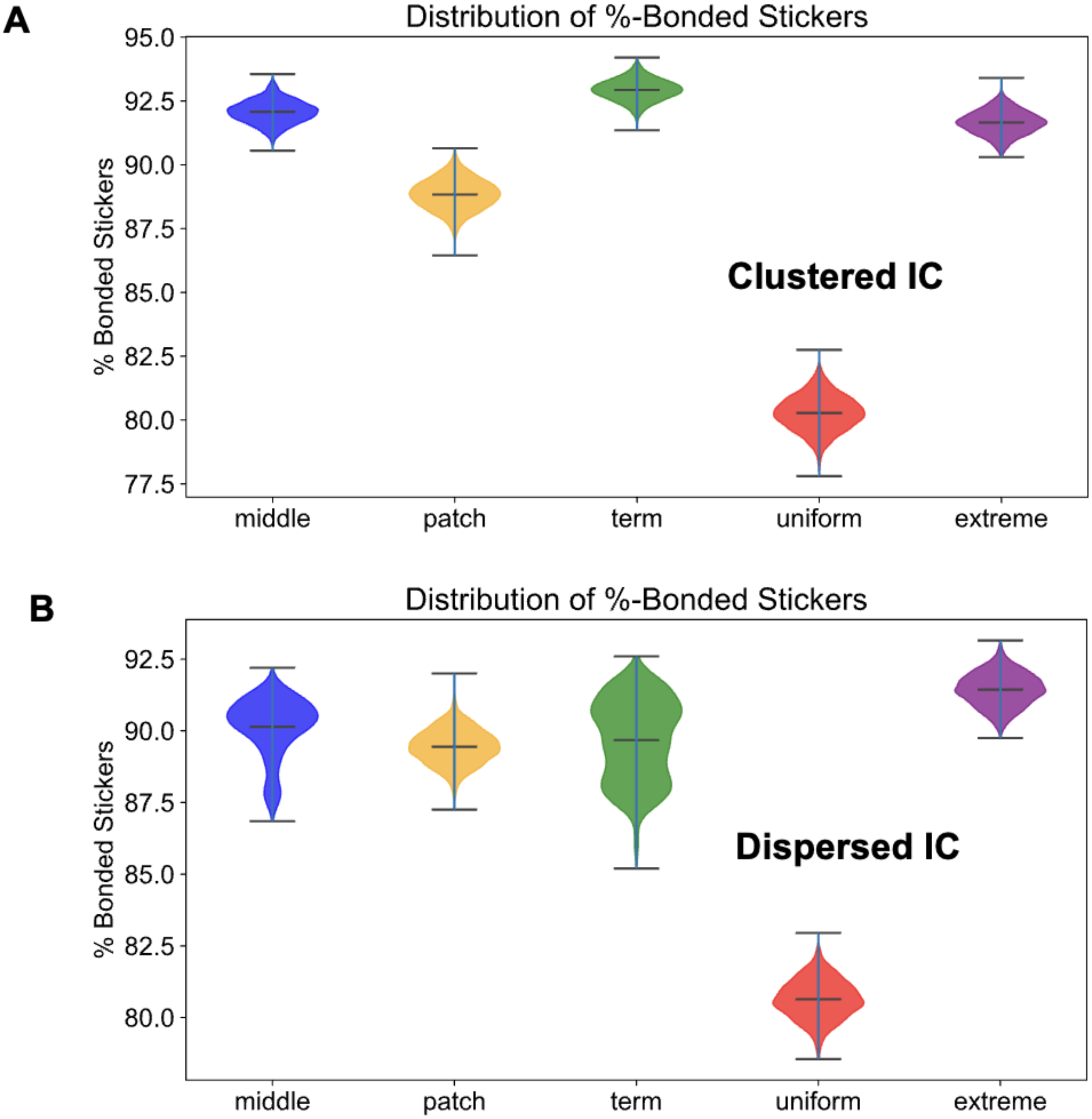


**Figure S2: Bound sticker fraction distribution of the hand-picked patterns** Distribution of the percentage of stickers engaged in specific heterotypic sticker–sticker bonds following relaxation for the five hand-picked patterns. **(A)** Simulations initiated from the clustered initial condition. **(B)** Simulations initiated from the dispersed initial condition. All systems were relaxed with $E_s = -6\ k_BT$ and $E_{ns} = -0.3\ k_BT$. The overall fraction of bound stickers remains high for all architectures, despite substantial differences in their final mesoscale organization; the largest differences between initial conditions occur for the terminal and middle patterns. $E_s = -6\ k_BT$ and $E_{ns} = -0.3\ k_BT$ are the relaxation conditions used for these comparisons.

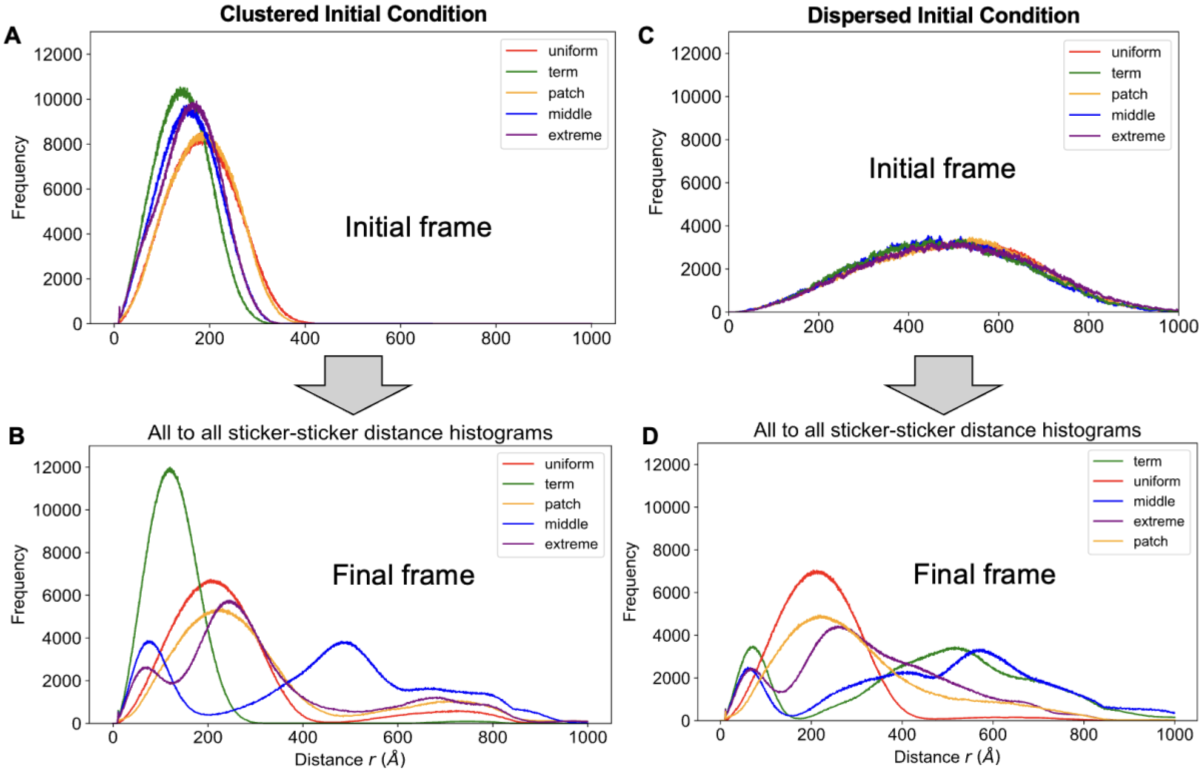


**Figure S3: Comparison of initial vs. final all to all sticker-sticker distance histograms**

All-to-all intermolecular sticker–sticker distance distributions for the five selected patterns before and after unbiased Langevin relaxation. **(A,B)** Clustered initial condition: distributions in the initial frame of unbiased relaxation (**A**) and final relaxed state (**B**). **(C,D)** Dispersed initial condition: distributions in the initial frame (**C**) and final relaxed state (**D**). Although the different patterns have similar distance distributions within a given initial condition prior to relaxation, their final distributions diverge strongly. In particular, the middle and extreme patterns develop multiple characteristic distance scales associated with their spatially heterogeneous, multiphasic organization. Sticker–sticker distributions include all 7,960,000 unique intermolecular sticker pairs and were pooled over five independent replicates.

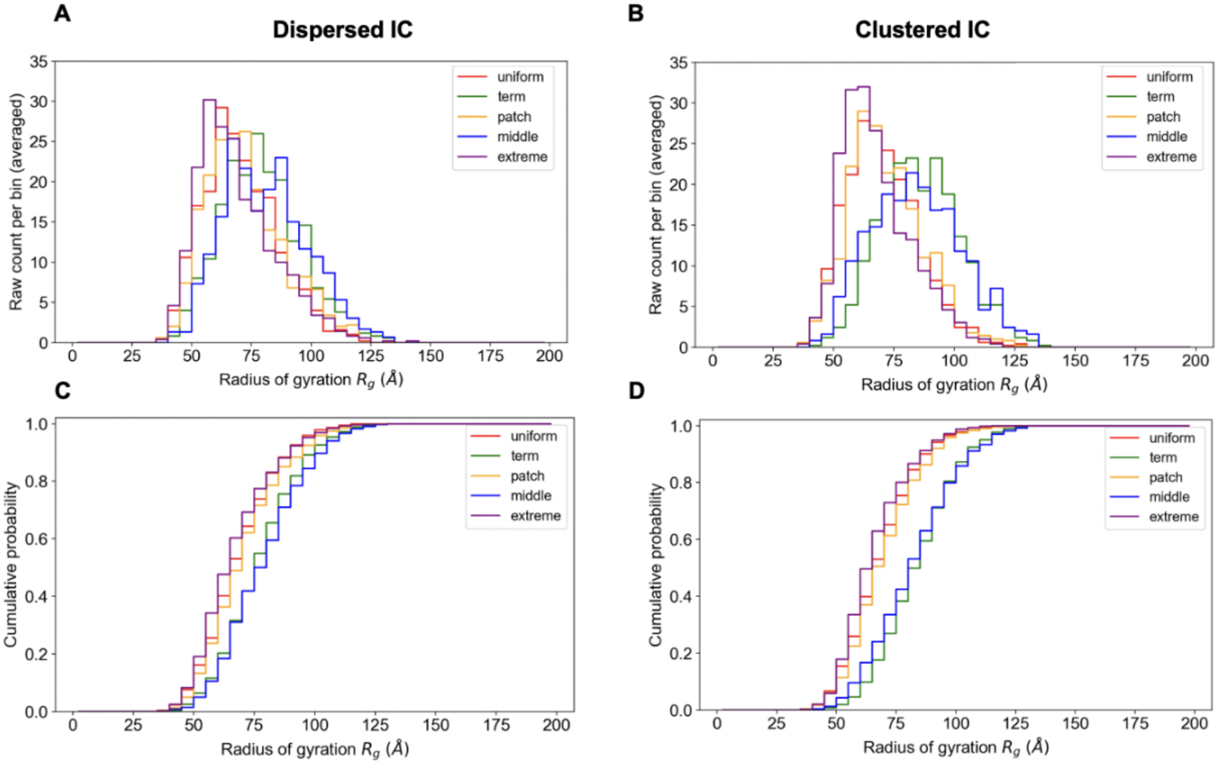


**Figure S4: Histograms and CDFs of chain radius of gyration for selected patterns**

Chain radius-of-gyration ($R_g$) distributions for the five selected sticker patterns following relaxation. **(A,B)** Histograms of $R_g$ for the dispersed (**A**) and clustered (**B**) initial conditions; histogram counts are averaged over five independent simulations. **(C,D)** Corresponding cumulative distribution functions for the dispersed (**C**) and clustered (**D**) initial conditions. Differences in $R_g$ across architectures provide an independent measure of pattern-dependent chain compaction and complement the end-to-end distance analysis in Fig. 3A and 3B.

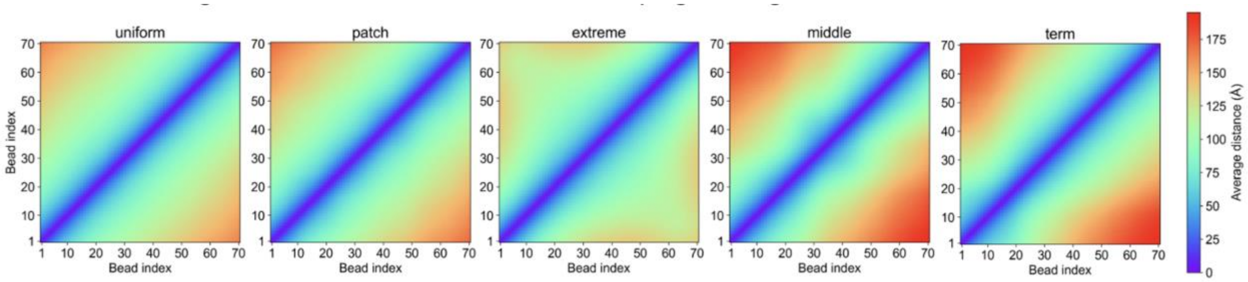


**Figure S5: Same chain distance heatmaps give insight to chain conformation**

Average pairwise distances between bead positions along individual chains for the uniform, patchy, extreme, middle, and terminal architectures. Each heatmap reports the mean spatial distance between bead $i$and bead $j$, with bead indices ranging from 1 to 70 and color indicating average distance in Å. The different off-diagonal distance profiles reflect architecture-dependent chain conformations: extreme chains are comparatively compact, whereas middle and terminal chains show larger separations between distant contour positions. These measurements complement the end-to-end distance and $R_g$distributions and support the pattern-dependent chain organizations proposed in the main text.

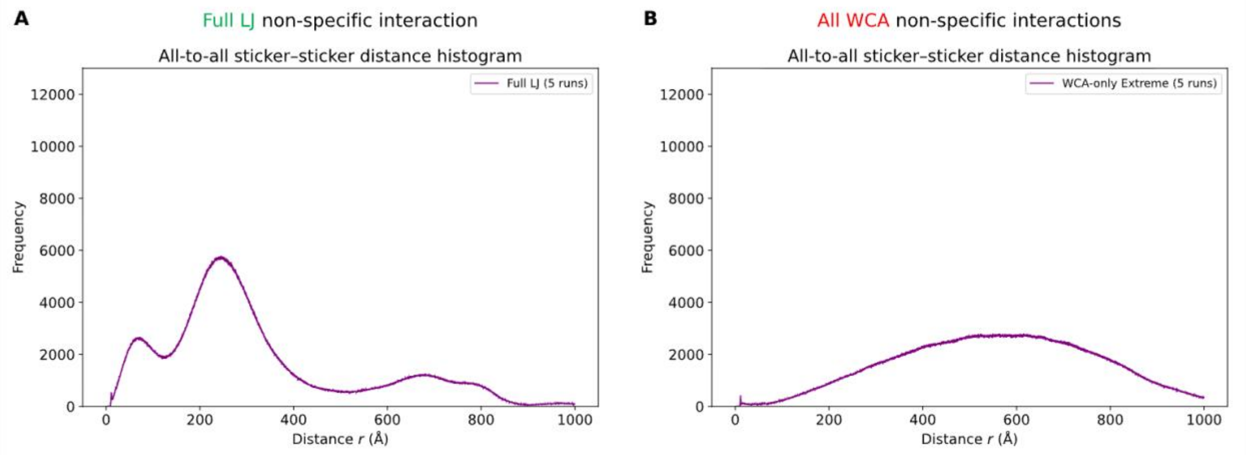


**Figure S6: Nonspecific attraction promotes spatial cohesion and internal organization of the extreme architecture.**

All-to-all intermolecular sticker–sticker distance distributions for the extreme pattern following relaxation from the dispersed initial condition at -6 kT. **(A)** Reference condition with full Lennard-Jones (LJ) interactions between all bead pairs. **(B)** Control condition with repulsive-only Weeks–Chandler–Andersen (WCA) interactions between all bead pairs, eliminating both intra- and interchain nonspecific attraction while retaining the original short-range repulsive forces. Specific sticker–sticker bonding interactions remain unchanged. Under full LJ interactions, the distance distribution exhibits distinct peaks associated with heterogeneous spatial organization. In contrast, the WCA condition produces a broad distance distribution, indicating loss of the characteristic spatial organization despite substantial sticker-mediated cluster connectivity.

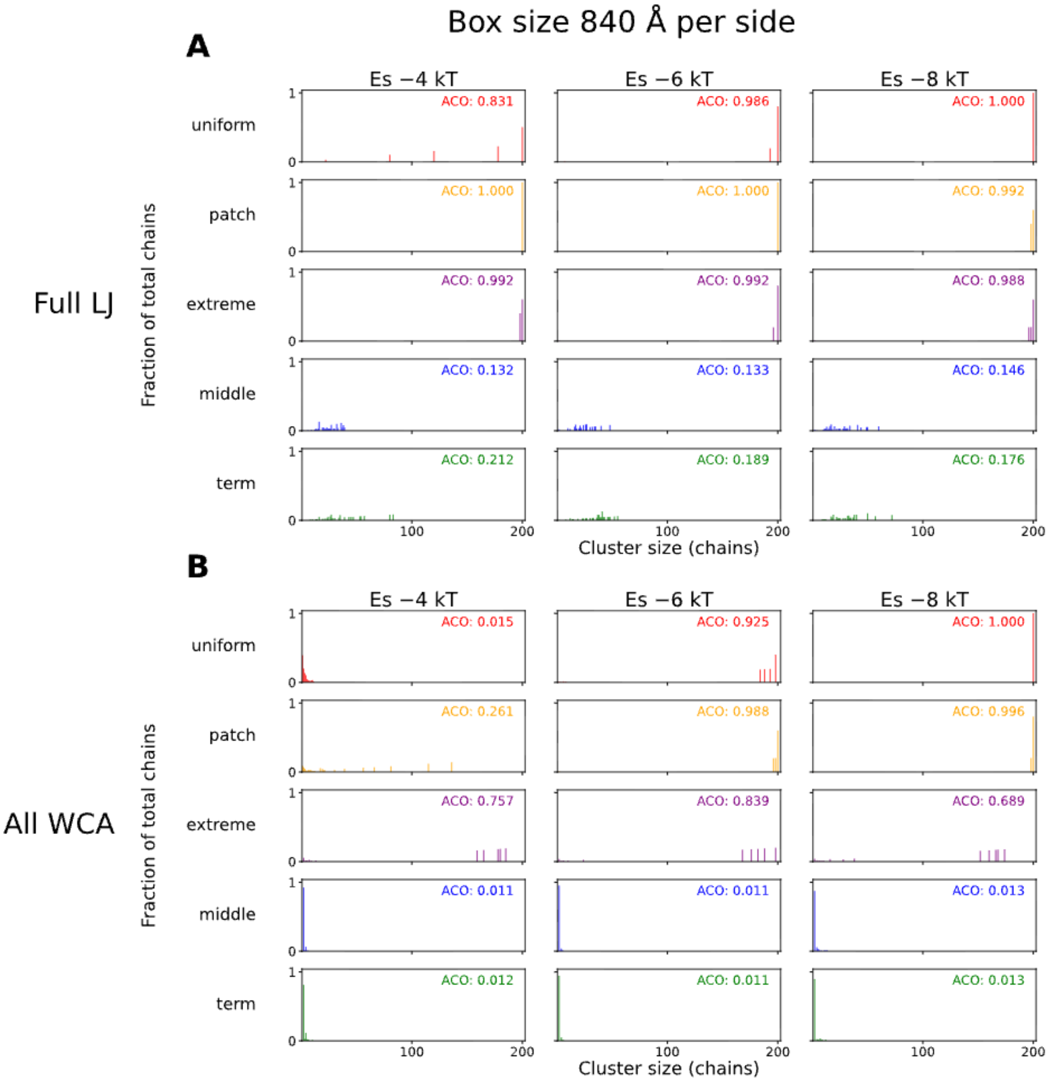


**Figure S7: Sticker pattern controls cluster size distribution**

Cluster-size distributions for the five hand-picked patterns in a cubic simulation box of side length 840 Å, starting from the dispersed initial condition. Rows correspond to uniform, patchy, extreme, middle, and terminal patterns, and columns correspond to sticker interaction strengths $E_s = -4, -6,$ and $-8\,k_BT$. **(A)** Full Lennard-Jones (LJ) nonspecific interactions. **(B)** Repulsive-only Weeks–Chandler–Andersen (WCA) interactions between all nonbonded beads, eliminating both intra- and interchain nonspecific attraction while preserving short-range repulsion. Specific sticker–sticker interaction rules remain unchanged. Each distribution reports the fraction of total chains found in clusters of a given size; the corresponding average cluster occupancy (ACO) is indicated in each panel. Uniform and patchy sequences remain capable of producing large clusters at stronger sticker interaction energies in the absence of nonspecific attraction, whereas middle and terminal sequences remain predominantly restricted to small clusters across the investigated energies. The extreme sequence shows an intermediate response, retaining extensive sticker-driven connectivity but with reduced clustering when nonspecific attraction is removed. ACO increases as chains are incorporated into larger clusters.

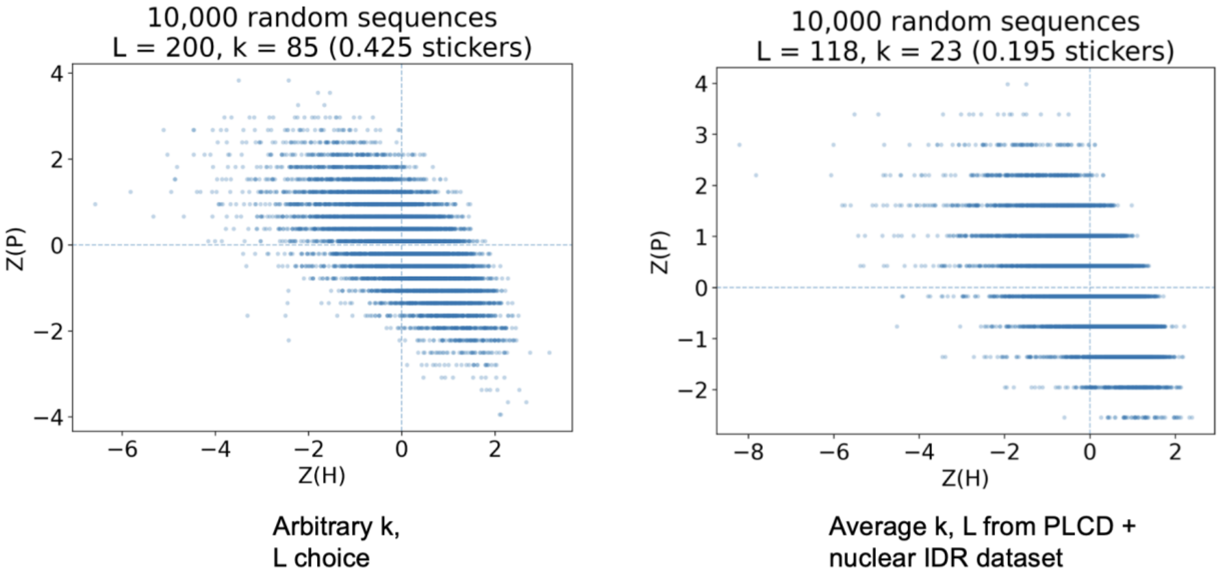


**Figure S8: Z(H) and Z(P) of random sequences**

Scatter plots of $Z(H)$ versus $Z(P)$ for 10,000 randomly generated sequences at fixed sequence length $L$ and sticker count $k$. **(A)** $L = 200$, $k = 85$, corresponding to a sticker fraction of 0.425. **(B)** $L = 118$, $k = 23$, corresponding to a sticker fraction of 0.195, chosen to approximate the mean length and sticker fraction of the combined PLCD and nuclear-IDR datasets. Both ensembles exhibit a bounded, anticorrelated distribution in $Z(H)$–$Z(P)$ space, illustrating the intrinsic constraint between sticker dispersion and sticker adjacency even for randomly patterned sequences of fixed composition.

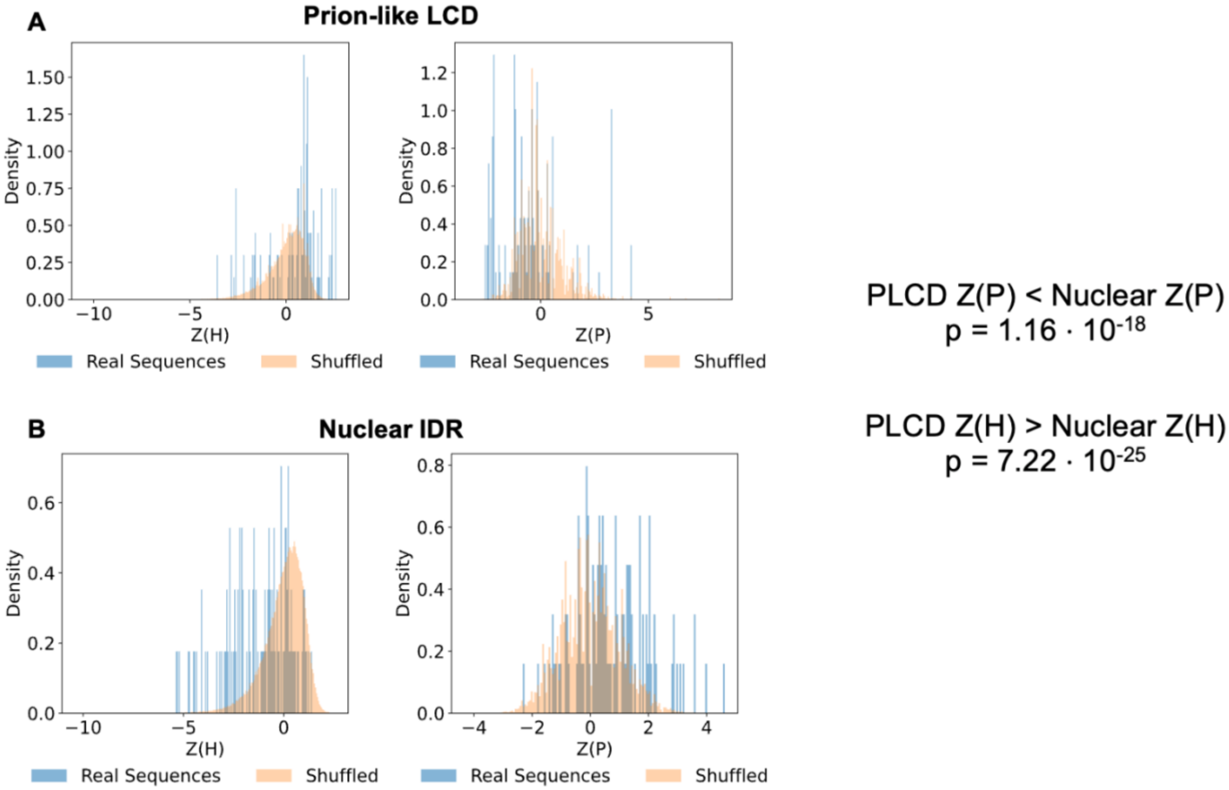


**Figure S9: Z(H) and Z(P) histograms of Nuclear IDRs and PLCDs compared to random shuffles**

Distributions of normalized dispersion, $Z(H)$, and patchiness, $Z(P)$, for naturally occurring sequences and composition-preserving shuffled controls. **(A)** Prion-like low-complexity domains (PLCDs), with Tyr, Phe, and Arg designated as stickers. **(B)** Nuclear intrinsically disordered regions (IDRs), with Glu and Lys designated as stickers. Real sequences are shown in blue and shuffled controls in orange. Directional statistical comparisons between the real PLCD and nuclear-IDR datasets show that PLCDs have significantly greater dispersion, $Z(H)_{\mathrm{PLCD}} > Z(H)_{\mathrm{Nuclear}}$ ($p = 7.22 \times 10^{-25}$), and significantly lower patchiness, $Z(P)_{\mathrm{PLCD}} < Z(P)_{\mathrm{Nuclear}}$ ($p = 1.16 \times 10^{-18}$). One-sided Brunner–Munzel tests were used for the two directional hypotheses, with the joint hypothesis evaluated using an intersection–union test; the resulting joint $p$-value was $1.16 \times 10^{-18}$. These results support systematic differences in sticker organization between the two IDR classes.
